# Draft genome assembly of *Rhinosporidium seeberi* provides insights into its genomic landscape and phylogenomic placement

**DOI:** 10.64898/2026.12.29.777437

**Authors:** Susan James, Shabeesh Balan, Sandhya Chandrasekharan Vasanthakumari, Anoop Manakkadan, Raj Satheesh Chandran, Sankar Vaikom Hariharan, Satheesh Somaraj, Sreejith Pongillyathundi Sasidharan

## Abstract

*Rhinosporidium seeberi* causes rhinosporidiosis, a chronic mucosal infection in humans. But its life cycle and pathobiology remain poorly understood, owing to the lack of an *in vitro* culture system, an animal infection model, and a reference genome. Here, we report the first draft genome assembly of *R. seeberi* and characterise its genomic architecture, functional repertoire and evolutionary relationships. We generated a hybrid assembly from short- and long-read sequencing data using DNA isolated from sporangia of a histopathologically confirmed rhinosporidiosis case. The 20.4 Mb assembly comprises 45 contigs, with an N50 of 933.2 kb and 95.3% complete Benchmarking Universal Single-Copy Orthologs (BUSCOs). *R. seeberi* had the smallest genome among the nine ichthyosporean genomes examined. Annotation identified 7,737 protein-coding genes and revealed a compact, intron-poor genome architecture. Interspersed repeats accounted for only 1% of the genome, with predominantly LTR/Gypsy elements, whereas tandem-repeat regions covered 27.18%. The predicted proteins were enriched for regulation of macromolecule metabolic processes and organelle organisation. Metabolic reconstruction showed complete central carbon, nucleotide and lipid metabolism, alongside incomplete amino acid, cofactor, and glycan biosynthetic pathways. The assembly also showed conserved non-coding RNAs associated with translation, RNA processing and ribonucleoprotein function and components associated with selenocysteine incorporation. Phylogenomic analysis of 17 opisthokont taxa using 118 single-copy orthologues placed *R. seeberi* within Ichthyosporea as the sister lineage to the free-living *Chromosphaera perkinsii*, with 100% ultrafast bootstrap support. These findings establish the first genome-scale resource for *R. seeberi*, providing a framework for future investigations into its genomic organisation, metabolic potential, evolutionary history and pathobiology.

## Introduction

*Rhinosporidium seeberi* causes rhinosporidiosis, a chronic granulomatous infection in humans and animals, which presents as highly vascular, friable polypoid lesions on mucosal surfaces, most often in the nasal cavity and nasopharynx, and infrequently in the eyes, skin and other sites (Chakravarty et al., 2022; Fredricks et al., 2000; Herr, R. A. et al., 1999; Krishnamoorthi, 2025; Prabha, 2022; Prakash and Johnny, 2015; Putthia et al., 2018). The disease is endemic in tropical and subtropical areas and was reported to be highly prevalent in India and Sri Lanka (Giri et al., 2022; Krishnamoorthi, 2025). Disease risk has been associated with exposure to stagnant water, with pathogen entry presumed to occur through the nasal mucosa or the lacrimal drainage pathway (Chakravarty et al., 2022; França et al., 1994; Giri et al., 2022; Krishnamoorthi, 2025; Prakash and Johnny, 2015; Rajesh Raju and Sandeep, 2018). Histopathological observations of infected tissues indicate that *R. seeberi* develops from endospores into trophocytes which mature into sporangia (Herr, R. A. et al., 1999; Mendoza and Vilela, 2013). Within the sporangium, nuclear multiplication occurs without cytokinesis, producing a large number of endospores, which are subsequently released through an apical pore (Delfino et al., 2016; Mendoza et al., 1999; Mendoza and Vilela, 2013). However, to date, *R. seeberi* has not been detected in environmental samples, and its environmental life cycle and natural reservoir remain unknown (Fredricks et al., 2000; James et al., 2027).

Although rhinosporidiosis is rarely fatal, except when a polypoidal mass blocks airways, it causes substantial morbidity through recurrence, secondary infection, bleeding and mucosal damage (Krishnamoorthi, 2025; Putthia et al., 2018; Ranganathan et al., 2025; Varghese et al., 2021). Diagnosis of rhinosporidiosis is primarily based on clinical presentation and histopathological analysis of the infected tissue for characteristic sporangia and endospores (Chakravarty et al., 2022). 18S ribosomal RNA gene-based PCR assays have also been used for detection and identification of *R. seeberi* (Fredricks et al., 2000; Herr, R. A. et al., 1999; Saha et al., 2002). Management mainly relies on surgical excision, but recurrence is common, potentially due to residual endospores or secondary contamination at the surgical site (Arora et al., 2022; Mathew et al., 2021; Varghese et al., 2021). Dapsone has also been used as adjunctive pharmacological therapy to inhibit sporangial maturation, though evidence for its clinical benefit is limited (Arora et al., 2022; Banjara et al., 2025).

The taxonomic identity of *R. seeberi* was debated and was earlier classified as a protozoan and later as a fungus based on morphology and histochemical staining (Vilela and Mendoza, 2012). Molecular phylogenetics based on 18S rRNA sequences subsequently placed it within the Ichthyosporea (Mesomycetozoea), an aquatic parasitic lineage that branches close to the animal-fungal boundary (Herr, R. A. et al., 1999; Vilela and Mendoza, 2012). Nevertheless, the pathobiology of *R. seeberi* remains poorly understood. The inability to propagate the organism *in vitro*, together with the lack of an animal infection model, has impeded investigations into its life cycle and pathogenic mechanisms (James et al., 2027; Krishnamoorthi, 2025).

The absence of a reference genome for *R. seeberi* has hindered its genome-wide characterisation to understand the life cycle and pathobiology, the development of robust molecular diagnostics, the identification of species-specific molecular targets for drugs, and understanding its taxonomic affinities and evolutionary history (Miao et al., 2020). Here, we report the first draft genome assembly of *R. seeberi* generated using hybrid short-read and long-read sequencing, as a resource for genomic characterisation, improving taxonomic resolution, comparative analyses, and studies of pathogenicity.

## Materials and methods

### Rhinosporidiosis sample collection

*R. seeberi* sporangia samples were isolated as described previously (Sasidharan et al., 2025) from the nasal polyp samples resected from the rhinosporidiosis cases as part of the treatment modality from the Department of Otolaryngology, Government Medical College, Thiruvananthapuram, Keralam, India. The study was approved by the Human Ethics Committee of Government Medical College, Thiruvananthapuram, Keralam, India (06/19/2024/MCT: dtd 12/04/2024). The participants aged >18 years who provided informed, written consent to participate in the study after receiving a full explanation of the study’s protocols and objectives were included in the study. Patients with a confirmed diagnosis of rhinosporidiosis via histopathology and 18S rRNA gene PCR were selected (Sasidharan et al., 2025). We isolated and pooled sporangia from the affected tissue of a single individual for genome sequencing.

### DNA isolation from *R. seeberi* sporangia

DNA was extracted from *R. seeberi* sporangia as we described previously (Sasidharan et al., 2025). Briefly, sporangia were manually isolated from infected tissue and subjected to serial phosphate-buffered saline washes. Genomic DNA was extracted using a combination of manual and column-based methods. DNA concentration was determined using the NanoDrop Spectrophotometer (Thermo Fisher Scientific) and the Qubit™ dsDNA HS Assay Kit (Cat No. Q32854, Thermo Fisher Scientific) according to the manufacturer’s instructions. The integrity of the extracted genomic DNA was assessed using agarose gel electrophoresis and the DNA Integrity Number (DIN), using the Agilent Genomic DNA ScreenTape® system on the Agilent 2200 TapeStation (Agilent Technologies, USA).

### Library preparation and Sequencing

To enable hybrid genome assembly, we generated both short-read (Illumina) and long-read (Oxford Nanopore) sequencing data for the sample. Short-read libraries were prepared from ∼50 ng of Qubit-quantified genomic DNA using the QIAseq FX DNA Library Kit (Qiagen), involving enzymatic fragmentation with end-repair and A-tailing, ligation of index-incorporated Illumina adapters, and 6 cycles of indexing PCR. Libraries were purified, quality-checked on an Agilent 4150 TapeStation, and sequenced on an Illumina NovaSeq platform (2 × 150 bp paired-end) (Supplementary methods). Long-read libraries were prepared by cleaning DNA with AMPure XP beads, followed by end-repair and dA-tailing (NEBNext Ultra II), barcoding with the Native Barcoding Kit SQK-NBD114.96 (Oxford Nanopore Technologies), and ligation of sequencing adapters. The library was quantified by Qubit and sequenced on a PromethION 24 using a FLO-PRO114M flow cell (Supplementary methods).

### *De novo* hybrid genome assembly

The raw Illumina reads were trimmed for adapter removal and low-quality read filtering (reads with quality score <30 and length <20) using Trimgalore-v0.4.0 (https://github.com/FelixKrueger/TrimGalore). The Nanopore raw reads were processed using Porechop-v0.2.4 (https://github.com/rrwick/Porechop) for the removal of adapter sequences. Hybrid genome assembly was carried out using both processed short- and long-read data with HASLR-v0.8a1 (Haghshenas et al., 2020) using default parameters. Genome assembly statistics and nucleotide composition were assessed using QUAST v5.2.0 (Gurevich et al., 2013), BBMap v39.45 (Bushnell, 2014) and EMBOSS CompSeq (Rice et al., 2000). We used QUAST and BBMap to evaluate assembly size, contiguity, GC content, and sequence composition, while CompSeq determined genome-wide mononucleotide frequencies. The assembly was validated for completeness and quality using Benchmarking Universal Single-Copy Orthologs (BUSCO) v5.4.7 with eukaryota_odb10 as the lineage dataset (Huang and Li, 2023; Manni et al., 2021) (Supplementary methods).

### Repetitive elements Annotation

Repetitive elements in the *R. seeberi* genome were characterised using complementary approaches. A species-specific repeat library was built *de novo* with RepeatModeler v2.0.9 (Flynn et al., 2020) with repeat-family classification against Dfam v4.0. Interspersed repeats were annotated by masking the assembly with RepeatMasker v4.2.4 in default mode with RMBlast v2.17.1+ using this *de novo* library, without additional reference libraries. Tandem Repeats Finder (TRF) v4.10.0-rc.2 (Benson, 1999) was used to identify tandem repeats, and overlapping predictions were merged into non-redundant regions with BEDTools v2.31.1 to calculate genome occupancy. Interspersed and tandem repeat annotations were summarised separately because they overlap. (Supplementary Methods).

### Protein-coding gene prediction

We performed gene/protein prediction using the eukaryotic gene prediction tool BRAKER-v3.0.8 (Gabriel et al., 2024). The predicted proteins were further annotated functionally using eggNOG-mapper v2 against the eggNOG 5.0 database, with a minimum E-value threshold of 0.001 (Supplementary Methods).

### Functional annotation of predicted proteins

The resulting annotations were used for functional classification, protein domain analysis, and characterisation of Clusters of Orthologous Groups (COG) functional categories, Gene Ontology (GO) terms, and Kyoto Encyclopedia of Genes and Genomes (KEGG) pathway and orthology assignments (Cantalapiedra et al., 2021). GO terms assigned by eggNOG-mapper were summarised by gene count for Biological Process (BP), Molecular Function (MF) and Cellular Component (CC), and the 20 most frequent terms per ontology were plotted. The COG categories were tabulated by protein counts and proportions (Supplementary Methods).

For independent KEGG annotation, the complete predicted proteome was searched against the KEGG GENES eukaryotic reference database (refeuk.pep) using BlastKOALA. Assigned KEGG Orthology (KO) identifiers were summarised by functional category, and associated pathway annotations were examined to characterise the representation of major metabolic functions. Annotation counts and proportions were used descriptively.

Protein domain architecture analysis was performed using Pfam domain assignments extracted from the eggNOG-mapper annotation file. Domain abundance was calculated as the number of proteins containing each domain, with percentages calculated relative to the Pfam-annotated proteins. Protein-level domain architectures were characterised by the number and combinations of domains assigned to each protein, and recurrent architectures were identified by their frequency across the predicted proteome.

### Non-coding RNA annotation

We annotated non-coding RNA (ncRNA) genes in the *R. seeberi* genome assembly using a covariance-model search against Rfam together with a tRNA-specific pipeline. Structured ncRNAs (rRNA, snRNA, snoRNA, ribozymes, and other regulatory RNAs) were identified by searching against the Rfam database (release 15.1, 4,227 families) (Ontiveros-Palacios et al., 2025) using Infernal v1.1.5 (Nawrocki and Eddy, 2013). Transfer RNA genes were predicted separately using tRNAscan-SE v2.0.13 (Chan et al., 2021; Lowe and Chan, 2016) in eukaryotic search mode (covariance models: TRNAinf-euk, TRNAinf-euk-SeC), which combines a first-pass covariance model scan with Infernal for structural confirmation and isotype-specific re-scoring. This additionally classifies candidate pseudogenes and selenocysteine tRNAs. tRNA predictions from the two methods were cross-checked by genomic coordinates to remove redundancy, with the tRNAscan-SE call retained as the tRNA gene set given its isotype-specific models and pseudogene screening (Supplementary Methods).

### Metabolic pathways reconstruction and annotation

Metabolic pathway annotation was performed using KEGG Orthology (KO) assignments obtained from eggNOG-mapper results. The KO identifiers assigned to the predicted proteins were extracted and submitted to the KEGG Mapper Reconstruct tool (https://www.kegg.jp/kegg/mapper/reconstruct.html), which maps KO identifiers to KEGG pathway modules and reference pathway maps. KO assignments, enzyme classifications, and pathway associations were integrated to infer the metabolic capabilities of the *R. seeberi* genome (Supplementary Methods).

### Comparative genomics and phylogenomic analysis

For comparative genomics analysis of *R. seeberi*, Ichthyosporea and related opisthokont lineages were selected based on genome availability in the National Center for Biotechnology Information (NCBI) genome dataset, with species from other Ichthyosporea as the ingroup and Choanoflagellata, Filasterea and Rotosphaerida as outgroups. The representative assemblies were chosen using assembly quality, scaffold number and genome completeness, followed by protein-coding gene predictions using BRAKER3. Orthogroups were inferred from proteomes of *R. seeberi* and the selected species using OrthoFinder v3.1.5 (Emms and Kelly, 2015, 2019). The species tree was inferred using the Species Tree Inference from All Genes (STAG) method and rooted using Species Tree Root Inference from Duplication Events (STRIDE), as implemented in OrthoFinder (Supplementary Methods). The OrthoFinder species tree was independently evaluated using maximum-likelihood analysis of strict single-copy orthogroups. Protein sequences were aligned using MAFFT v7.526, and maximum-likelihood phylogenetic inference was performed using IQ-TREE v3.1.3 (Wong et al., 2026) with ModelFinder for model selection and partition merging (Kalyaanamoorthy et al., 2017). Branch support was evaluated using 1,000 ultrafast bootstrap (UFBoot) (Hoang et al., 2018) and 1,000 Shimodaira-Hasegawa approximate likelihood-ratio test (SH-aLRT) replicates. The resulting phylogeny was compared with the OrthoFinder species tree to assess topological consistency (Supplementary Methods).

## Results

### Sequencing and *de novo* genome assembly of *R. seeberi*

DNA was extracted from approximately 500 mature *R. seeberi* sporangia isolated from infected tissue samples from a histopathologically confirmed case, from which a library was prepared and sequenced (Fig.1A–E). Illumina sequencing generated 56.46 million reads, of which 54.96 million (97.35%) were retained after processing. Nanopore sequencing generated 3.36 million reads, with a mean read length of 1,268 bp, a read N50 of 2,060 bp, and a mean quality score of Q12.5. After processing, 3.34 million reads were retained, with a read N50 of 2,258 bp and a mean quality score of Q13.9 (Table S1). We assembled the genome using both short- and long-read data with the HASLR hybrid assembler. The final *R. seeberi* genome assembly comprised 45 contigs totalling 20.395 Mb, with the largest contig of 1.452 Mb and an N50 of 933.2 kb (Fig. 1F; Table 1). The assembly was highly contiguous, with 31 contigs ≥50 kb accounting for 99.52% of the total assembly. The assembly contained no ambiguous bases or gaps and had a GC content of 39.14%. Nucleotide composition showed relatively similar proportions of adenine (30.45%) and thymine (30.42%), and cytosine (19.60%) and guanine (19.54%) (Table 1, Table S1). BLAST searches against NCBI NT found matches for 37 of the 45 contigs. Of these, 31 had matches longer than 500 bp, mostly to metazoans, and no best match showed clear host or microbial contamination (Table S2). BUSCO analysis of the draft genome with the Eukaryota_odb10 dataset identified 95.3% complete BUSCOs (243/255), including 94.5% single-copy and 0.8% duplicated BUSCOs (Fig. 1G). Only 2.7% were fragmented, and 2% were missing, indicating high completeness of the genome assembly (Table 1).

**Fig. 1.**
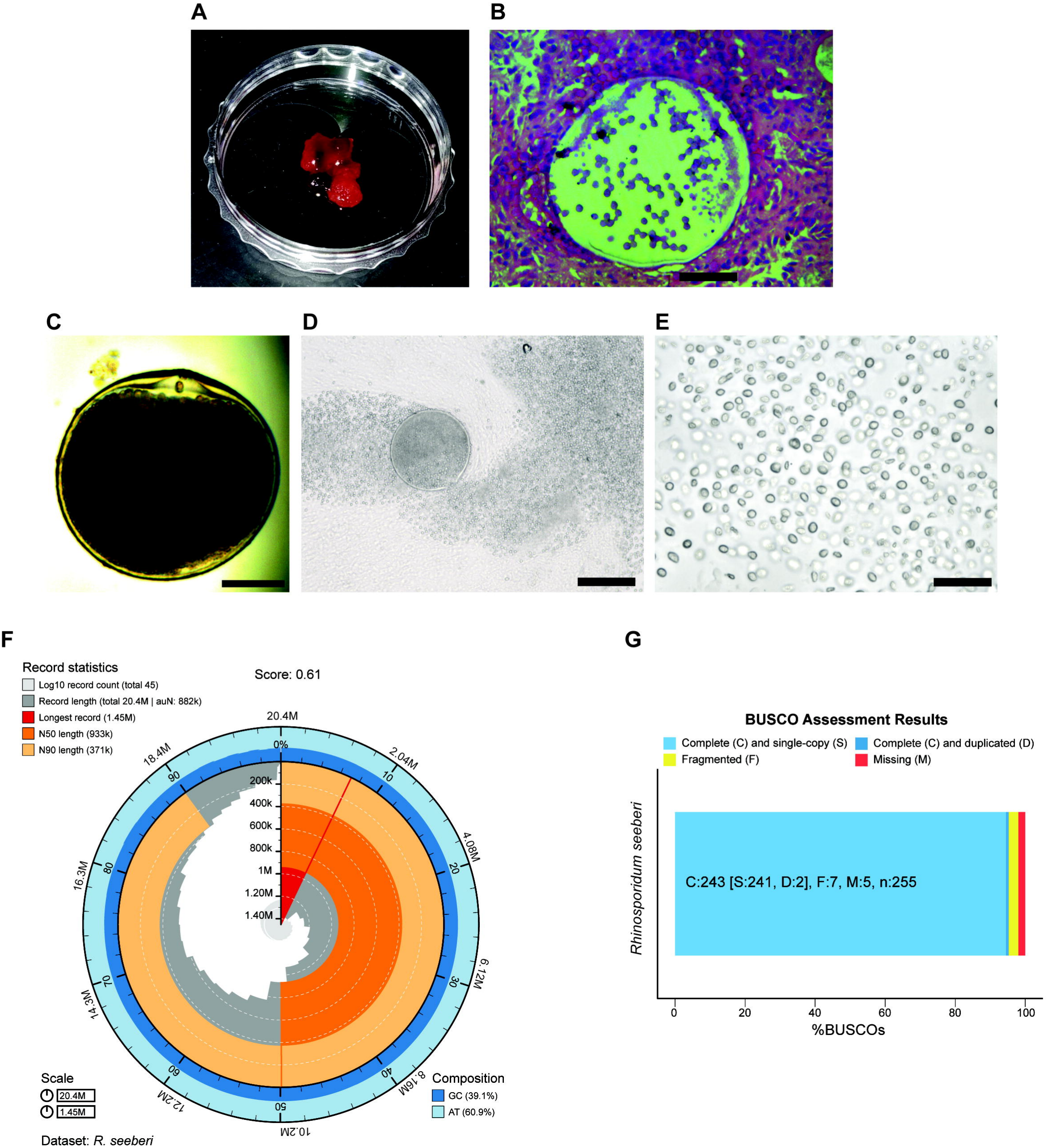
Gross morphology of rhinosporidiosis tissue, histopathological confirmation, microscopic characteristics of sporangia, and genomic quality assessment of *R. seeberi.* **(A)** Gross appearance of the excised rhinosporidiosis tissue specimen from the patient showing a reddish, lobulated mass. **(B)** Histopathological section showing a mature sporangium containing numerous endospores, surrounded by host tissue (H&E staining; scale bar = 50 µm). **(C)** Light micrograph showing a mature, thick-walled sporangium containing numerous endospores (scale bar = 50 µm). Approximately 500 such sporangia were used for genomic DNA isolation. **(D)** Microscopic image showing a sporangium releasing the spores (scale bar = 200 µm). **(E)** Microscopic view showing numerous released endospores (scale bar = 50 µm).

**Table 1:** Summary of genome assembly, quality assessment, gene prediction, repeats, and non-coding RNA annotation of *R. seeberi*.

| **Section** | **Category** | **Parameter** | **Value** |
|---|---|---|---|
| **Assembly** | Assembly | Assembly size (bp) | 2,03,95,053 |
|  |  | Number of contigs | 45 |
|  |  | Largest contig (bp) | 14,51,698 |
|  |  | Contigs ≥1 Mb | 8 |
|  |  | N50 (bp) | 9,33,183 |
|  |  | N90 (bp) | 3,71,086 |
|  |  | L50 / L90 | 09 / 23 |
|  |  | auN (bp) | 8,81,629 |
|  |  | Assembly in contigs ≥50 kb | 99.52% |
|  |  | Ambiguous bases/gaps | 0 |
|  |  | GC content (%) | 39.14 |
|  | BUSCO completeness | BUSCO complete | 95.3% (243/255) |
|  |  | Complete, single-copy | 94.5% (241) |
|  |  | Complete, duplicated | 0.8% (2) |
|  |  | Fragmented | 2.7% (7) |
|  |  | Missing | 2.0% (5) |
| **Genome annotation** | Repeats | Interspersed repeats | 203,888 bp (1.00%) |
|  |  | LTR/Gypsy | 162,708 bp (0.80%) |
|  |  | Tandem repeats (TRF, non-redundant) | 5.54 Mb (27.18%) |
|  | Protein-coding genes | Predicted genes | 7,737 |
|  |  | Predicted proteins | 7,850 |
|  |  | Mean gene length (bp) | 1,846.90 |
|  |  | Mean protein length (aa) | 571.8 |
|  |  | Mean exons per transcript | 1.95 |
|  |  | Median exons per transcript | 1 |
|  |  | Single-exon / Multi-exon transcripts | 4,306 / 3,544 |
|  |  | Gene density (genes per Mb) | ~379 |
|  |  | Genes with multiple predicted transcripts | 110 |
| **Non-coding RNA** | Non-coding RNA | Transfer RNA genes | 108 (8,245 bp) |
|  |  | Degenerate tRNA-like loci | 1 (74 bp) |
|  |  | 5S ribosomal RNA | 23 (2,731 bp) |
|  |  | Spliceosomal snRNAs (U1, U2, U4, U5, U6) | 8 (1,162 bp) |
|  |  | RNase P / RNase MRP | 2 (1,043 bp) |
|  |  | Small nucleolar RNAs (incl. U3) | 9 (954 bp) |
|  |  | Signal recognition particle RNA (RF00017) | 1 (304 bp) |
|  |  | 5′ ureB small RNA (RF02514) | 1 (298 bp) |
|  |  | Selenocysteine insertion sequence (RF00031) | 1 (63 bp) |
|  |  | **Total** | **154 (14,874 bp)** |

For assembly, N50/N90 are the contig lengths at which 50%/90% of the assembly is contained in contigs of that length or longer; L50/L90 are the minimum number of contigs needed to reach 50%/90% of the assembly; auN is the area under the Nx curve and summarises genome assembly contiguity based on the distribution of contig lengths. LTR, long terminal repeat; TRF, Tandem repeat finder. For non-coding RNA, when two Rfam models matched the same locus on the same strand, only the higher-scoring hit was retained (SRP RNA, best model RF00017). The table therefore lists 154 loci (109 tRNA-type and 45 other ncRNAs) spanning 14,874 bp.

### Repetitive landscape of the *R. seeberi* genome

Repeat annotation using RepeatModeler identified nine *de novo* repeat families, including two classified as long terminal repeat (LTR)/Gypsy, one as short interspersed nuclear element (SINE)/5S, and six unknown elements. RepeatMasker annotated 203.9 kb (1%) of interspersed repeats, predominantly LTR/Gypsy elements (162.7 kb; 0.80%), together with SINEs (3.0 kb; 0.01%) and unclassified interspersed repeats (38.2 kb; 0.19%) (Table 1, Table S3). No long interspersed nuclear elements (LINEs) or DNA transposons were reported in RepeatMasker. Simple repeats accounted for 368.3 kb (1.81%), while low-complexity regions accounted for 82.6 kb (0.40%) (Table S3). TRF initially identified 87,973 tandem-repeat loci. After merging overlapping intervals, 52,132 non-redundant regions spanning 5.54 Mb were retained, corresponding to 27.18% of the assembly. These regions had a mean length of 96.5 bp, a median length of 73 bp, and a maximum length of 16,155 bp (Table S3). Tandem repeat analysis revealed that repeat content varies widely among contigs, with a small subset of contigs accounting for most of the total repeat length (Figs. S1A and S1B). Taken together, the *R. seeberi* genome exhibits a repeat landscape dominated by tandem-repeat regions, with a relatively low abundance of recognisable interspersed transposable elements.

### Genome Annotation

The CDS/protein prediction was performed for the sample using the assembled draft genome along with the reference protein dataset of related species (*Sphaeroforma arctica* JP610) through BRAKER3. The CDS/proteins were identified through an evidence-based prediction method that involves incorporating experimental data (known proteins from a related class) to improve prediction accuracy. BRAKER3 predicted 7,737 genes and 7,850 transcripts, encoding 7,850 proteins. The annotation comprised 15,322 CDS and exon features and 7,484 introns. Median gene and protein lengths were 1,461 bp and 442 aa, respectively, with an average of 1.95 exons per transcript. Of the predicted transcripts, 4,306 were single-exonic and 3,544 multi-exonic, while 110 genes had multiple predicted transcripts (Table 1, Table S4).

### Functional annotation of predicted proteins

We performed functional annotation for the predicted proteins using the eggNOGmapper program, which uses precomputed Orthologous Groups (OGs) and phylogenies from the eggNOG database to transfer functional information from fine-grained orthologs. A total of 4266 proteins were annotated successfully out of 7850 predicted proteins (Table S5). Of the 4,266 predicted proteins in the assembly, the large majority received at least one functional annotation. Coverage was highest against the clusters of orthologous groups (COG) database (4,218 proteins, 98.9%) and Pfam (4,169 proteins, 97.7%), while KEGG orthologs and Gene Ontology (GO) terms were assigned to 3,328 (78%) and 3,303 (77.4%) proteins, respectively. KEGG pathway mapping, which requires proteins to fall within curated metabolic or signalling maps, was achieved for 2,212 proteins (51.8%) (Table S6).

Gene ontology analysis of the annotated proteins showed enrichment for the terms involving regulation of macromolecule metabolic processes and organelle organisation (Fig. S2A; Table S7). The fully predicted protein set (7,850 entries) was independently searched against the KEGG GENES eukaryote reference database (refeuk.pep) using BlastKOALA. This search assigned KEGG Orthology (KO) identifiers to 3,595 proteins (45.8% of the query set). The annotated proteins spanned all major BlastKOALA functional categories, with the largest contributions coming from genetic information processing, protein families involved in signalling and cellular processes (Fig. S2B). Annotations for pathways showed metabolism of carbohydrates, lipids, amino acids, cofactors, and vitamins. COG classification showed enrichment in proteins of unknown function (15.66%), posttranslational modification (11.09%) and signal transduction (11.02%), with the remaining proteins distributed across diverse cellular, metabolic and molecular functions (Fig. S2C).

Pfam domain scanning identified 2,913 distinct domain families across the proteome (Fig. S2D). The most abundant domains were canonical, broadly conserved families involved in signaling and nucleic acid metabolism: protein kinase domains (Pkinase; 159 proteins, 3.8% of PFAM-annotated proteins), WD40 repeats (125 proteins, 3%), the DEAD-box helicase C-terminal domain (Helicase_C; 64 proteins, 1.5%), the RNA recognition motif (RRM_1; 54 proteins, 1.3%), and the DEAD-box helicase domain itself (50 proteins, 1.2%) (Table S8). Single-domain proteins were the most common architecture, accounting for 2,367 proteins (56.8%), while the remainder carried multi-domain arrangements (Table S9). Among 4,169 Pfam-annotated proteins, DEAD and Helicase_C were the most frequently co-annotated pair (*n* = 50 proteins), a combination typical of DEAD-box RNA helicases (Fig. S2E; Table S10). Eight dynein-associated domains occurred in an identical set of 15 proteins, consistent with a single gene family. Retrotransposon-associated domains (for example, Retrotrans_gag with RVT_1; *n* = 33), P-type ATPase domains (Cation_ATPase with E1-E2_ATPase; *n* = 20) and two-component signalling domains (HisKA with HATPase_c; *n* = 14) also co-occurred. These patterns provide a framework for generating testable hypotheses about domain architecture and gene-family organisation in *R. seeberi*.

### Non-coding RNA prediction in *R. seeberi*

A total of 154 ncRNA genes were annotated in the 20.4 Mb *R. seeberi* assembly, spanning ∼14.9 kb (0.07% of the genome) (Table 3). Of these, 109 were tRNA-type loci (108 tRNA genes, eight of which contain introns and one pseudogene), representing all 20 standard amino acids plus selenocysteine, and 45 were other structured ncRNAs (Tables S11–S13). Ribosomal RNA annotation recovered 23 copies of the 5S rRNA gene, but the 18S, 5.8S and 28S rRNA genes were not detected. This could be attributed to the limitations of assembly or detection of highly repetitive rDNA regions. The spliceosomal machinery was represented by eight snRNA genes (U1, U2, U4, U5, U6) and the nucleolar machinery by nine snoRNA genes, including two U3 copies. We also identified RNase P and RNase MRP, a single SRP RNA gene (one redundant hit was collapsed into the higher-scoring model at the same locus), and a candidate selenocysteine insertion sequence (SECIS) element. Together, these analyses indicate that the *R. seeberi* genome contains a diverse repertoire of conserved ncRNAs associated with translation, RNA processing and ribonucleoprotein function.

### Metabolic pathway reconstruction in *R. seeberi*

KEGG Mapper reconstructed pathway maps and modules using KEGG orthologue identifiers. Metabolic pathways (722 proteins) constituted the largest representation, followed by biosynthesis of secondary metabolites (295 proteins), cofactors (113 proteins), carbon metabolism (81 proteins), and amino acids (75 proteins) (Table S14). KEGG module reconstruction of *R. seeberi* revealed substantial representation of core carbon, nucleotide and lipid metabolism, together with variable completeness of amino acid, cofactor and glycan biosynthetic pathways (Table S15).

Complete modules (for every step in the module) were identified for glycolysis, gluconeogenesis, pyruvate oxidation, the tricarboxylic acid cycle, the pentose phosphate pathway, galactose utilisation via the Leloir pathway, glycogen biosynthesis and degradation, and the glyoxylate cycle (Table S15). Lipid metabolism included complete modules for fatty acid biosynthesis and elongation, β-oxidation, triacylglycerol synthesis and degradation, and phosphatidylcholine and phosphatidylethanolamine biosynthesis, whereas several sterol and sphingolipid biosynthesis modules were incomplete. Nucleotide metabolism showed complete modules for *de novo* purine and pyrimidine biosynthesis, ribonucleotide and deoxyribonucleotide synthesis, and several nucleotide degradation pathways were complete (Table S15). Amino acid metabolism included complete modules for threonine and histidine biosynthesis, histidine degradation, methionine salvage, ornithine and proline metabolism, the shikimate pathway, tyrosine degradation and glutathione biosynthesis. Several pathways for serine, methionine, branched-chain, and lysine biosynthesis, as well as multiple aromatic amino acid biosynthesis routes, were incompletely represented (Table S15).

Cofactor metabolism included complete modules for coenzyme A, biotin, tetrahydrofolate, tetrahydrobiopterin, eukaryotic one-carbon interconversion and selected pyridoxal-5′-phosphate and lipoic acid biosynthesis pathways. By contrast, several modules for thiamine, riboflavin, NAD, pantothenate, heme and ubiquinone biosynthesis were incomplete. Among the reported electron-transport modules, succinate dehydrogenase linked to ubiquinone was the only complete module identified, likely reflecting uncaptured mitochondrial-encoded or divergent subunits (Table S15).

Glycan metabolism included complete modules for UDP-N-acetylglucosamine (UDP-GlcNAc) biosynthesis via both the eukaryotic fructose-6-phosphate-dependent and GlcNAc salvage pathways, as well as for UDP-glucose, GDP-mannose, UDP-galactose, UDP-glucuronate/UDP-galacturonate and GDP-fucose biosynthesis and N-glycan precursor biosynthesis. However, modules for N-glycan trimming, high-mannose and mannose-type O-glycan biosynthesis, glycosylphosphatidylinositol-anchor assembly and several glycosaminoglycan pathways were incomplete (Table S15). UDP-GlcNAc biosynthesis indicates the potential to produce a precursor required for chitin biosynthesis, in addition to broader glycoconjugate biosynthesis. Whether this contributes to sporangial wall formation in *R. seeberi* requires identification of chitin synthase machinery and direct biochemical characterisation of the sporangial wall. Terpenoid metabolism included complete modules for the mevalonate pathway of C5 isoprenoid biosynthesis and non-plant eukaryotic C10-C20 isoprenoid biosynthesis (Table S15). These pathways may support production of precursors for essential cellular functions, including membrane-associated processes and protein prenylation.

Taken together, these pathway profiles indicate substantial genomic representation of core metabolic functions alongside incomplete representation of several alternative biosynthetic pathways. However, their functional activity remains to be established biochemically.

### Orthology inference, comparative genomics and phylogenomic analysis

For the comparative genomic analysis, the ingroup was the class Ichthyosporea, represented by *Sphaeroforma arctica*, *Sphaeroforma sirkka*, *Creolimax fragrantissima*, *Amoebidium appalachense*, *Ichthyophonus hoferi*, *Abeoforma whisleri*, *Chromosphaera perkinsii*, and *Pirum gemmata*. The outgroup consisted of the two closest sister lineages: Choanoflagellata (*Monosiga brevicollis*, *Salpingoeca rosetta*, *Choanoeca flexa*), Filasterea (*Capsaspora owczarzaki*, *Ministeria vibrans*, *Pigoraptor chileana*, *Pigoraptor vietnamica*) and Rotosphaerida (*Fonticula alba*, *Parvularia atlantis*, *Fonticula-like sp.*) (Table S16). Among the eight other ichthyosporean genomes examined, *R. seeberi* had the smallest assembly (20.4 Mb), followed by *C. perkinsii* (36.7 Mb) (Table S16). The genome assemblies of *Abeoforma whisleri* and *Pirum gemmata* showed substantial fragmentation, and BUSCO analysis revealed very low completeness (1.6% and 4.7%, respectively); therefore, both species were excluded from downstream analyses (Table S16).

OrthoFinder analysis assigned 179,200 of 206,548 proteins (86.8%) from 17 species to 16,196 orthogroups. Among these, 3,068 orthogroups (15,200 proteins; 7.4%) were species-specific, 1,010 were present in all 17 species, and 118 were strictly single-copy. Of the 7,737 *R. seeberi* proteins, 7,053 (91.2%) were assigned to orthogroups, and 41 orthogroups containing 223 proteins (2.9%) were specific to *R. seeberi* (Tables S16 and S17). OrthoFinder inferred a species tree from 559 orthogroups using the STAG algorithm, followed by rooting with STRIDE. In the resulting rooted topology, *R. seeberi* was placed as sister to *C. perkinsii*. This relationship also appeared in the unrooted STAG tree, indicating it did not depend on root placement (Figs. S3A and S3B).

To assess the phylogenetic placement of *R. seeberi*, maximum-likelihood phylogenetic reconstruction was performed using 118 strict single-copy orthologues identified across 17 taxa. The concatenated amino-acid alignment comprised 155,538 positions, with no missing alignment data. We rooted the tree using *Fonticula-like sp.*, *Fonticula alba*, and *P. atlantis* as outgroup taxa, selected based on their taxonomic placement within Rotosphaerida, outside Holozoa. The remaining 14 taxa constituted Ichthyosporea, Filasterea and Choanoflagellata. The analysis recovered *R. seeberi* as sister to *C. perkinsii* with maximal support (SH-aLRT = 100%; ultrafast bootstrap = 100%), consistent with the topology inferred from the OrthoFinder species tree of 559 orthogroups (Figs. 2A, S3A, S3B). This relationship is also concordant with the taxonomic classification, which assigns both species to the class Ichthyosporea and order Dermocystida. The phylogeny also recovered the major taxonomic groups, including Ichthyosporea, Filasterea and Choanoflagellata. Taken together, the analyses showed close phylogenetic affinity of *R. seeberi* and *C. perkinsii* among the taxa examined.

**Fig. 2.**
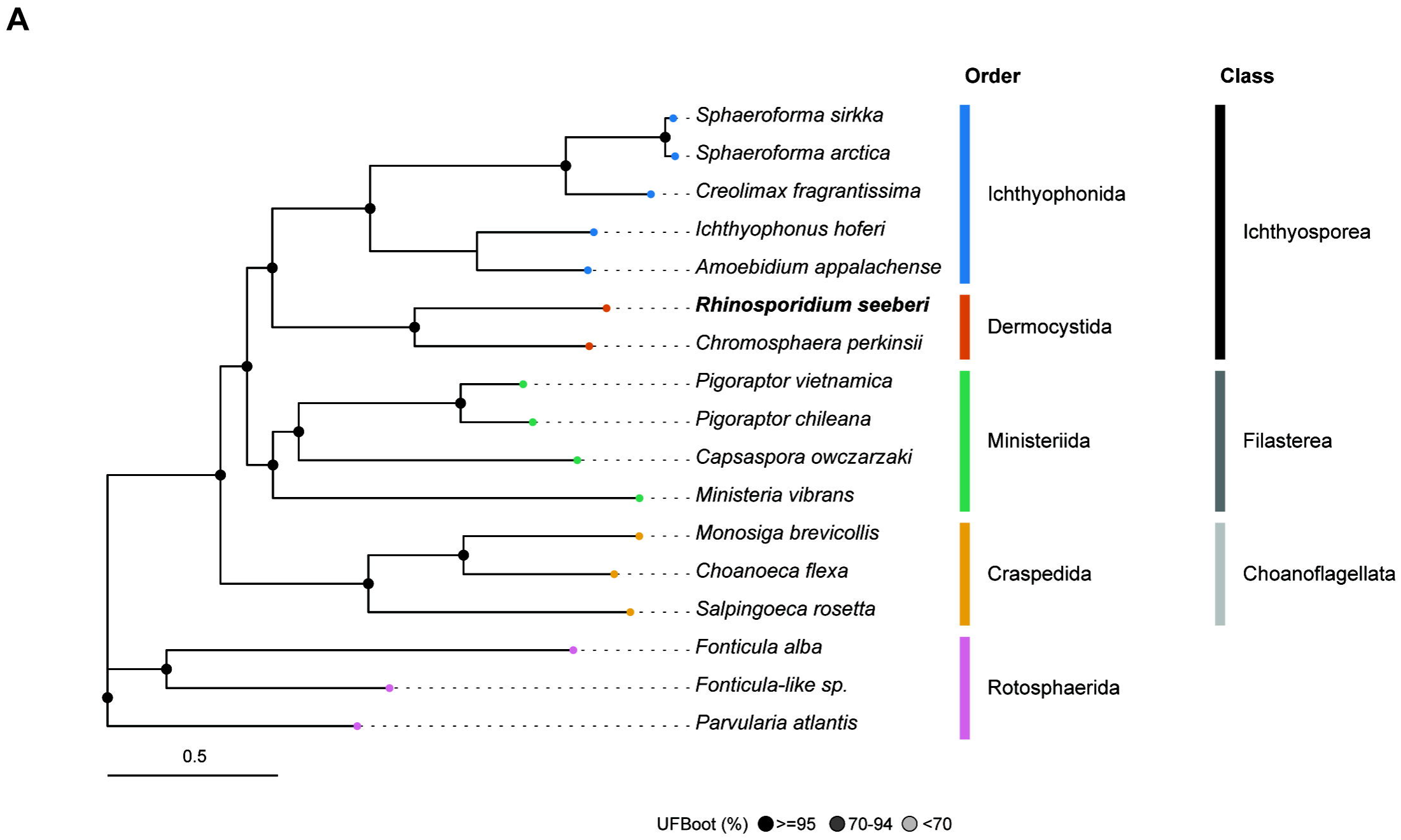
Phylogenetic affinity of *R. seeberi* inferred from strict single-copy orthologues. (**A**) Maximum-likelihood species tree of 17 taxa inferred from a concatenated alignment of 118 strict single-copy orthologous proteins (155,538 amino acid positions) using IQ-TREE 3.1.3. The alignment contained no missing data. The tree was rooted using Fonticula-like sp., *Fonticula alba* and *Parvularia atlantis* as outgroup taxa, representing Rotosphaerida. Circles at nodes indicate branch support based on SH-aLRT and ultrafast bootstrap (UFBoot, 1,000 replicates): black, ≥95%; grey, 70-94%; light grey, <70.

## Discussion

Genomic investigation of *R. seeberi* has been limited because the organism cannot be cultured axenically, is available only from infected host tissue, and its natural environmental reservoir and life cycle remain poorly characterised (Fredricks et al., 2000; Vilela and Mendoza, 2012). Here, we report a hybrid short- and long-read *de novo* genome assembly of *R. seeberi*, generated from DNA extracted directly from sporangia obtained from a histopathologically confirmed case of rhinosporidiosis (Sasidharan et al., 2025). The assembly provides the first genome-scale characterisation of *R. seeberi*, describing its genomic features and phylogenetic affinity among the Ichthyosporea and other opisthokont lineages.

Our results showed that, at 20.4 Mb, the *R. seeberi* genome is the smallest among the nine available ichthyosporean genomes (Table S16) (Shabardina et al., 2024). Comparative analyses of unicellular holozoans have inferred a compact ancestral genome, with later, lineage-specific expansions in Ichthyophonida attributable, at least in part, to transposable-element (TE) proliferation (Grau-Bové et al., 2017). But the repeat architecture of *R. seeberi* shows no evidence of such expansion, and the interspersed repeats account for only 1% of the assembly, with mostly LTR/Gypsy elements. This is below the 5-9% TE coverage in the Choanoflagellate *Salpingoeca rosetta* and in the ichthyophonid *Sphaeroforma*, *Abeoforma* and *Pirum*, and similar to that of most unicellular holozoans (<2.5%) (Grau-Bové et al., 2017). Repeat-depleted (repetitive/satellite regions and TEs) genomes of *Corallochytrium* (1.8%) and *C. perkinsii* (3.8%) were interpreted as secondarily streamlined, as their repeat depletion coincides with an independent collapse of intron density (Grau-Bové et al., 2017). Interestingly, tandem repeats in *R. seeberi* covered 27.18% of the assembly, indicating the genome is depleted specifically of TE elements rather than of repetitive DNA. However, this estimate has to be cautiously interpreted as it is sensitive to detection parameters, demanding experimental validation, and cross-study TE comparisons are constrained by different annotation pipelines (Sarre et al., 2024; Suga et al., 2013).

Annotation of the *R. seeberi* genome revealed 7,737 genes (7,850 transcripts; 379 genes/Mb), with gene models spanning 14.3 Mb, or 70% of the assembly. The gene architecture was markedly intron-poor, with 54.9% of transcripts being single-exon, and 7,484 predicted introns in total, equivalent to approximately 0.55 introns per kbp of coding sequence. This is comparable to the dermocystid *C. perkinsii* (0.7 introns/kbp CDS) (Grau-Bové et al., 2017). The compactness therefore appears to reflect reduced interspersed repeats and intron content rather than loss of conserved genes, as evidenced by BUSCO analysis. Taken together, this suggests compact genomic architecture may be characteristic of Dermocystida, although limited by the comparison of only two genomes. Additionally, the compact genome of free-living *C. perkinsii* suggests that genome compactness in *R. seeberi* is not necessarily a consequence of parasitism (Keeling and Slamovits, 2005). Determining whether this genomic architecture in Dermocystida reflects ancestral genome compactness or lineage-specific genome reduction requires future comparative analyses of gene density, intron content and metabolic capacity.

Functional annotation has shown putative roles for 54.3% of the predicted proteome in *R. seeberi*, with high representation of conserved protein domains and categories associated with diverse cellular and metabolic functions. However, a substantial proportion of proteins remain uncharacterised and lack assigned biological functions. This may include highly divergent or lineage-specific proteins, and characterisation of this subset could provide mechanistic insights into the pathobiology of *R. seeberi*. The enrichment of proteins involved in macromolecule metabolism, organelle organisation and signal transduction provides preliminary insights into the cellular regulatory machinery of *R. seeberi*. The representation of protein kinases and WD40 repeat-containing proteins points to diverse regulatory mechanisms, and DEAD-box helicases and RNA recognition motifs indicate proteins involved in RNA processing and gene expression. This may be relevant to the complex developmental cycle of *R. seeberi*, involving extensive synchronous nuclear divisions, followed by cytoplasmic partitioning and endospore formation (Delfino et al., 2016). The identification of retrotransposon-associated proteins, supported by their overlap with LTR/Gypsy-annotated regions, provides genomic evidence for the presence of Gypsy-related sequences in its coding repertoire. This highlights their potential contribution to genome evolution through the accumulation of genetic variation.

Despite being compact, the *R. seeberi* genome retains a recognisable repertoire of conserved RNA components for translation, splicing, RNA processing and protein targeting. However, the absence of 18S, 5.8S and 28S rRNA genes likely reflects incomplete assembly of repetitive rDNA rather than true gene loss, as the 18S rRNA gene is well characterised in *R. seeberi* for diagnostics and phylogenetic studies, and we have also shown it in the same sequenced sample (Sasidharan et al., 2025). Our results showed that the *R. seeberi* genome encodes tRNA(Sec), a candidate SECIS element, *O*-phosphoseryl-tRNA(Sec) selenium transferase (SepSecS) and Selenocysteine-specific elongation factor (eEFSec), along with members of selenoprotein-related families (Table S5). These findings indicate that a selenocysteine incorporation pathway may be retained in *R. seeberi* despite its loss at the base of the fungal lineage (Hoffman et al., 2023; Lobanov et al., 2007). However, the presence of functional selenoproteins and active selenocysteine incorporation remain to be experimentally validated.

The metabolic reconstruction indicates that *R. seeberi* has a largely autonomous core metabolism, including complete glycolysis, gluconeogenesis, the tricarboxylic acid (TCA) cycle, the pentose phosphate pathway, nucleotide biosynthesis, fatty acid metabolism, and glycan-precursor pathways, which argues against metabolic reduction seen in obligate parasites. However, pathway completeness cannot exclude host dependence on nutrients. Resistance to axenic culture may be due to missing nutrients or developmental cues rather than genome reduction (Mendoza et al., 1999). Therefore, the incomplete biosynthetic pathways may also provide cues for potential nutrient dependencies that could guide rational design of media for axenic culture and may identify host-dependent pathways for therapeutic targeting.

The genome encoded complete pathways for UDP-GlcNAc synthesis from fructose-6-phosphate (de novo; KEGG module M00892) and from GlcNAc (salvage; M01003), and for UDP-GlcA and UDP-GalA synthesis from UDP-glucose (M00999). The presence of both UDP-GlcNAc routes is of particular interest because UDP-GlcNAc is the direct precursor of chitin and may therefore contribute to sporangial wall formation, maintenance or remodelling, and endospore release. However, evidence for chitin synthase machinery in *R. seeberi* has been limited (Shabardina et al., 2024; Vilela and Mendoza, 2012). Despite this, the role of glycan synthesis and metabolism in developmental remodelling of the sporangial wall cannot be ruled out. The thick wall of intermediate sporangia thins during maturation, and mucoid-like inner wall layers are formed in mature sporangia (Herr, Roger A. et al., 1999), and release of endospores occurs through the apical pore upon exposure to water (Mendoza et al., 1999). We posit that sporangial walls remodel dynamically and glycan biosynthesis and metabolism may play a role in this process. The developmental stage-specific hydrophilic glycans in the sporangial wall may prime the mature sporangium for osmotically driven endospore release. Furthermore, complete mevalonate and C10-C20 isoprenoid modules indicate capacity for *de novo* prenyl diphosphate synthesis, which supplies protein prenylation and dolichol-dependent N-glycan precursor assembly, the latter consistent with the complete N-glycan precursor module. Biochemical validation of wall composition would link this metabolic capacity to the structural and developmental features of the *R. seeberi* life cycle.

Phylogenetic investigations have placed *R. seeberi* within the order Dermocystida, with early molecular analyses identifying members of the genus Dermocystidium among its closest known phylogenetic relatives (Fredricks et al., 2000; Herr, R. A. et al., 1999). Our genome-scale phylogenomics study strongly supports the placement of *R. seeberi* within Ichthyosporea, previously addressed with 18S sequences (Fredricks et al., 2000; Herr, R. A. et al., 1999; Shabardina et al., 2024). Recovery as sister to *C. perkinsii*, with maximal support from 118 single-copy orthologues and, independently, from a 559-orthogroup species tree, is consistent with its placement in Dermocystida (Grau-Bové et al., 2017). The results also add the first dermocystid parasite genome to the clade. The relationship is biologically suggestive as *C. perkinsii* divides by palintomic cleavage (Olivetta et al., 2024; Shah et al., 2024), which is similar in some respects to the synchronous nuclear divisions that precede endospore formation in *R. seeberi* sporangia (Mendoza and Vilela, 2013). This suggests that sporangial development may follow the ichthyosporean coenocyte-to-cellularisation programme (Shabardina et al., 2024).

Although this study provides insights into the *R. seeberi* biology, the limitations should be acknowledged. In this study, we used hybrid assembly from short- and long-read sequences, and the Nanopore reads were relatively shorter in our study. This could have affected the resolution of long repetitive regions and structurally complex loci. Thus, we couldn’t detect major rRNA genes and recovered repetitive elements only partially, suggesting that high-copy tandem arrays remain collapsed or unassembled. Since DNA was extracted from sporangia from infected tissue, there is a risk of host DNA contamination. However, the lack of human-specific gene amplification from the DNA preparation and no similarity matches with human or microbial sequences in nucleotide database searches provide evidence against this risk (Sasidharan et al., 2025). Although the genome assembly was generated from DNA isolated from multiple sporangia of a single clinical sample to obtain sufficient DNA and ensure a homogeneous population, the possibility of multiple strains or infections cannot be ruled out. This could contribute to fragmented or chimeric contigs in the assembly. Furthermore, as the ploidy and heterozygosity were not characterised, allelic variation, if present, may have been collapsed or represented as separate contigs, affecting genome size and gene copy-number estimates. Finally, the metabolic inferences largely depend on the KEGG orthologue assignment, so pathways may appear incomplete if genes lack an orthologue assignment. Besides, the predicted reconstructed pathways and their completeness also do not prove their function. In addition, the lack of transcriptomic, proteomic or biochemical data limited the experimental validity of these predicted pathways.

Future studies should include chromosome-scale assembly using ultra-long reads and chromatin-contact scaffolding to reveal genome organisation. Full-length transcriptome sequencing, independent annotation, and read-depth and synteny analyses are also needed to refine gene models and validate gene duplications. Experimental validation is also needed to test the pathway-based inferences from the genomic data. Finally, sequencing diverse clinical isolates and related taxa is needed to resolve intraspecific variation and lineage-specific genomic features. Despite these limitations, this draft genome provides a resource for advancing research on *R. seeberi* to understand its biology, life cycle, and pathogenesis, which could lead to the development of future diagnostic and therapeutic modalities.

## Data Availability

This Whole Genome Shotgun project has been deposited at DDBJ/ENA/GenBank under the accession JBSSUT000000000. The version described in this paper is version JBSSUT010000000. The sequencing data generated in this study have been deposited in the NCBI Sequence Read Archive (SRA) under the BioProject accession number PRJNA1338575. The corresponding BioSample accession is SAMN52481403 (MRU_TVM_Rseeberi_1). The assembled genome file and associated metadata are available under the same BioProject.

## CRediT authorship contribution statement

**S.J.**: Conceptualisation, Methodology, Resources, Investigation, Funding acquisition, Writing – Review & editing. **S.B.**: Methodology, Resources, Investigation, Data curation, Formal analysis, Visualisation, Supervision, Writing – Original draft, Review & editing. **S.C.V.**: Funding acquisition, Writing – Review & editing. **A.M.**: Methodology, Writing – Review & editing. **R.S.C.**: Resources, Writing – Review & editing. **S.V.H.**: Writing – Review & editing. **S.S.**: Resources, Investigation. **S.P.S.**: Conceptualisation, Methodology, Resources, Investigation, Data curation, Formal analysis, Visualisation, Supervision, Project administration, Writing – Original draft, Review & editing.

## Acknowledgements

The authors thank Dr Renju Raveendran, Principal, Government Medical College, Thiruvananthapuram, India, for the support. We also acknowledge Dr Sankar S., Dr Krishna G., and Dr Bindu G., former Nodal Officers of the Multidisciplinary Research Unit (MRU), and the Local Research Advisory Committee, MRU, Government Medical College, Thiruvananthapuram, India. We gratefully acknowledge technical assistance from Ms Manjusha V.L., Ms Thara B., and Ms Soumya S. We thank Genotypic Technology Pvt. Ltd., Bengaluru, India, for the sequencing services. We also acknowledge the Centre for Interdisciplinary Brain Sciences (CIBS), Institute of Mental Health and Neurosciences (IMHANS), Keralam, India, for the computational facility.

## Appendix A. Supplementary Information

The following are the electronic supplementary materials for this article:

1. Supplementary methods

2. Supplementary Figures (Fig. S1, Fig. S2, Fig. S3)

3. Supplementary Tables (Table S1 – S17)

## Supplementary Figure Legends

**Fig S1. Tandem repeat composition and contig-level distribution**. (**A**) Total tandem repeat length per contig, ordered by repeat content. Tandem repeat content was highly uneven across contigs. (**B**) The 20 most frequent tandem repeat motifs, ranked by number of occurrences. The AT motif was the most abundant (154 occurrences), followed by AAT (94) and A (89).

**Fig S2. Functional annotation and domain architecture of the predicted Rhinosporidium seeberi proteome.** (**A**) Gene Ontology (GO) classification of the annotated proteins. Bar charts display the top ten enriched terms within the three main categories: Biological Process, Molecular Function, and Cellular Component. The analysis is based on 3,303 genes with assigned GO annotations. (**B**) Pie chart representing the functional classification of the 7,850 predicted proteins using BlastKOALA against the KEGG GENES eukaryote reference database. A total of 3,595 entries (45.8% of the query set) were successfully assigned KEGG Orthology (KO) identifiers across various functional categories. (**C**) Distribution of Clusters of Orthologous Groups (COG) functional categories. The bar chart shows the number of proteins assigned to each standard COG category letter, highlighting the most enriched groups. COG functional categories: S, function unknown; O, posttranslational modification, protein turnover and chaperones; T, signal transduction mechanisms; J, translation, ribosomal structure and biogenesis; U, intracellular trafficking, secretion and vesicular transport; K, transcription; A, RNA processing and modification; E, amino acid transport and metabolism; I, lipid transport and metabolism; L, replication, recombination and repair; C, energy production and conversion; G, carbohydrate transport and metabolism; Z, cytoskeleton; D, cell cycle control, cell division and chromosome partitioning; P, inorganic ion transport and metabolism; H, coenzyme transport and metabolism; B, chromatin structure and dynamics; Q, secondary metabolites biosynthesis, transport and catabolism; F, nucleotide transport and metabolism; M, cell wall/membrane/envelope biogenesis; V, defense mechanisms; Y, nuclear structure; N, cell motility; and W, extracellular structures. (**D**) Histogram showing the distribution of the number of Pfam domains per protein. Most proteins are single-domain, with a lower frequency of proteins containing multiple domains. (**E**) The most frequent Pfam domains identified across the proteome. The horizontal bar chart displays the top domains (e.g., Pkinase, WD40, Helicase_C) and the corresponding number of proteins containing them.

**Fig S3. OrthoFinder species tree inferred from 559 orthogroups.** (**A**) Unrooted phylogenetic topology generated using the STAG algorithm. (**B**) Rooted phylogenetic tree generated by applying the STRIDE rooting algorithm to the STAG topology. In both the rooted and unrooted topologies, *Rhinosporidium seeberi* (highlighted in red) is resolved as the sister taxon to *Chromosphaera perkinsii* (highlighted in red and shaded pink), indicating that this sister-group relationship is robust and does not depend on root placement. The scale bar in (B) represents 0.1 substitutions per site.List of Supplementary Tables

**Table S1.** Summary of Illumina and Nanopore sequencing statistics and summary of de novo assembly statistics (HASLR), assembly quality and sequence composition of the *R. seeberi* genome

**Table S2.** Summary of BLAST homology hest hits between HASLR-assembled contigs and the NCBI NT database (Standalone BLASTn)

**Table S3.** Characterisation and genomic distribution of repetitive sequences in the *R. seeberi* genome using RepeatModeler, RepeatMasker and Tandem Repeats Finder

**Table S4.** Summary statistics of BRAKER3 gene prediction and structural annotation of the *R. seeberi* genome

**Table S5.** Functional annotation of *R. seeberi* proteins using eggNOG-mapper

**Table S6.** Summary of functional annotation coverage of the predicted *R. seeberi* proteome

**Table S7.** Distribution of the most frequently represented Gene Ontology (GO) terms in the predicted *R. seeberi* proteome

**Table S8.** Pfam domain families in the predicted *R. seeberi* proteome.

**Table S9.** Predicted Pfam domain annotations of selected proteins with the highest numbers of domain hits in the *R. seeberi* proteome.

**Table S10.** Pfam domain pairs co-occurring in *R. seeberi* proteins, ranked by shared protein count and Jaccard similarity.

**Table S11.** tRNA genes in *R. Seeberi* predicted by tRNAscan-SE

**Table S12.** Non-tRNA ncRNA families detected by Infernal/Rfam (cmscan) in *R. Seeberi*

**Table S13:** tRNA isotype summary predicted in *R. Seeberi*

**Table S14.** KEGG Mapper pathway reconstruction results showing the distribution of R. seeberi proteins across KEGG pathway categories.

**Table S15.** KEGG Mapper reconstruction results showing the distribution and completeness of functional modules in *R. seeberi*

**Table S16.** Taxonomic classification, genome accession numbers, genome assembly completeness and predicted proteome characteristics of *R. seeberi* and representative opisthokont species

**Table S17.** Summary of OrthoFinder analysis and *R. seeberi*-specific orthology statistics.

## References

Arora, R.D., Nagarkar, N.M., Chandran, M., 2022. Treatment of Rhinosporidiosis, in: Nagarkar, N.M., Mehta, R. (Eds.), Rhinosporidiosis. Springer Singapore, Singapore, pp. 77–81. 10.1007/978-981-16-8508-8_9.

Banjara, H., Satyapal, K., Ravi, A.K., Kaur, J., Rohilla, S., Dhaulakhandi, D.B., 2025. Rhinosporidiosis: A report of 104 cases from Raipur, Chhattisgarh (India). Tropical Parasitology 15(1), 12–20.

Benson, G., 1999. Tandem repeats finder: a program to analyze DNA sequences. Nucleic Acids Research 27(2), 573–580. 10.1093/nar/27.2.573.

Bushnell, B., 2014. BBMap: a fast, accurate, splice-aware aligner.

Cantalapiedra, C.P., Hernández-Plaza, A., Letunic, I., Bork, P., Huerta-Cepas, J., 2021. eggNOG-mapper v2: Functional Annotation, Orthology Assignments, and Domain Prediction at the Metagenomic Scale. Molecular Biology and Evolution 38(12), 5825–5829. 10.1093/molbev/msab293.

Chakravarty, S., Mehta, R., Nagarkar, N.M., 2022. Introduction, in: Nagarkar, N.M., Mehta, R. (Eds.), Rhinosporidiosis. Springer Singapore, Singapore, pp. 1-6. 10.1007/978-981-16-8508-8_1.

Chan, Patricia P., Lin, Brian Y., Mak, Allysia J., Lowe, Todd M., 2021. tRNAscan-SE 2.0: improved detection and functional classification of transfer RNA genes. Nucleic Acids Research 49(16), 9077–9096. 10.1093/nar/gkab688.

Delfino, D., Mendoza, L., Vilela, R., 2016. Rhinosporidium seeberi Nuclear Cycle Activities Using Confocal Microscopy. J Parasitol 102(1), 60–68. 10.1645/15-827.

Emms, D.M., Kelly, S., 2015. OrthoFinder: solving fundamental biases in whole genome comparisons dramatically improves orthogroup inference accuracy. Genome Biology 16(1), 157. 10.1186/s13059-015-0721-2.

Emms, D.M., Kelly, S., 2019. OrthoFinder: phylogenetic orthology inference for comparative genomics. Genome Biology 20(1), 238. 10.1186/s13059-019-1832-y.

Flynn, J.M., Hubley, R., Goubert, C., Rosen, J., Clark, A.G., Feschotte, C., Smit, A.F., 2020. RepeatModeler2 for automated genomic discovery of transposable element families. Proc Natl Acad Sci U S A 117(17), 9451–9457. 10.1073/pnas.1921046117.

França, G.V., Jr., Gomes, C.C., Sakano, E., Altemani, A.M., Shimizu, L.T., 1994. [Nasal rhinosporidiosis in children]. J Pediatr (Rio J) 70(5), 299–301. 10.2223/jped.691.

Fredricks, D.N., Jolley, J.A., Lepp, P.W., Kosek, J.C., Relman, D.A., 2000. Rhinosporidium seeberi: a human pathogen from a novel group of aquatic protistan parasites. Emerg Infect Dis 6(3), 273–282. 10.3201/eid0603.000307.

Gabriel, L., Brůna, T., Hoff, K.J., Ebel, M., Lomsadze, A., Borodovsky, M., Stanke, M., 2024. BRAKER3: Fully automated genome annotation using RNA-seq and protein evidence with GeneMark-ETP, AUGUSTUS and TSEBRA. bioRxiv. 10.1101/2023.06.10.544449.

Giri, A.K., Padhan, S., Galhotra, A., 2022. Epidemiology of Rhinosporidiosis, in: Nagarkar, N.M., Mehta, R. (Eds.), Rhinosporidiosis. Springer Singapore, Singapore, pp. 7–16. 10.1007/978-981-16-8508-8_2.

Grau-Bové, X., Torruella, G., Donachie, S., Suga, H., Leonard, G., Richards, T.A., Ruiz-Trillo, I., 2017. Dynamics of genomic innovation in the unicellular ancestry of animals. eLife 6, e26036. 10.7554/eLife.26036.

Gurevich, A., Saveliev, V., Vyahhi, N., Tesler, G., 2013. QUAST: quality assessment tool for genome assemblies. Bioinformatics 29(8), 1072–1075. 10.1093/bioinformatics/btt086.

Haghshenas, E., Asghari, H., Stoye, J., Chauve, C., Hach, F., 2020. HASLR: Fast Hybrid Assembly of Long Reads. iScience 23(8). 10.1016/j.isci.2020.101389.

Herr, R.A., Ajello, L., Taylor, J.W., Arseculeratne, S.N., Mendoza, L., 1999. Phylogenetic analysis of Rhinosporidium seeberi’s 18S small-subunit ribosomal DNA groups this pathogen among members of the protoctistan Mesomycetozoa clade. J Clin Microbiol 37(9), 2750–2754. 10.1128/jcm.37.9.2750-2754.1999.

Herr, R.A., Mendoza, L., Arseculeratne, S.N., Ajello, L., 1999. Immunolocalization of an endogenous antigenic material of Rhinosporidium seeberi expressed only during mature sporangial development. FEMS Immunology & Medical Microbiology 23(3), 205–212. 10.1111/j.1574-695X.1999.tb01240.x.

Hoang, D.T., Chernomor, O., von Haeseler, A., Minh, B.Q., Vinh, L.S., 2018. UFBoot2: Improving the Ultrafast Bootstrap Approximation. Mol Biol Evol 35(2), 518–522. 10.1093/molbev/msx281.

Hoffman, K.S., Chung, C.Z., Mukai, T., Krahn, N., Jiang, H.K., Balasuriya, N., O’Donoghue, P., Söll, D., 2023. Recoding UAG to selenocysteine in Saccharomyces cerevisiae. Rna 29(9), 1400–1410. 10.1261/rna.079658.123.

Huang, N., Li, H., 2023. compleasm: a faster and more accurate reimplementation of BUSCO. Bioinformatics 39(10), btad595. 10.1093/bioinformatics/btad595.

James, S., Sasidharan, S.P., Das, A.G., Manakkadan, A., Vasanthakumari, S.C., Hariharan, S.V., Somaraj, S., Chandramohanan, P., Anilkumar, T.V., Balan, S., 2027. Evaluation of zebrafish (Danio rerio) as a potential experimental host for Rhinosporidium seeberi under laboratory exposure conditions. Microbial Pathogenesis 222, 108921. 10.1016/j.micpath.2026.108921.

Kalyaanamoorthy, S., Minh, B.Q., Wong, T.K.F., von Haeseler, A., Jermiin, L.S., 2017. ModelFinder: fast model selection for accurate phylogenetic estimates. Nature Methods 14(6), 587–589. 10.1038/nmeth.4285.

Keeling, P.J., Slamovits, C.H., 2005. Causes and effects of nuclear genome reduction. Current Opinion in Genetics & Development 15(6), 601–608. 10.1016/j.gde.2005.09.003.

Krishnamoorthi, S., 2025. Rhinosporidiosis. Trop Parasitol 15(1), 54–55. 10.4103/tp.tp_18_25.

Lobanov, A.V., Fomenko, D.E., Zhang, Y., Sengupta, A., Hatfield, D.L., Gladyshev, V.N., 2007. Evolutionary dynamics of eukaryotic selenoproteomes: large selenoproteomes may associate with aquatic life and small with terrestrial life. Genome Biology 8(9), R198. 10.1186/gb-2007-8-9-r198.

Lowe, T.M., Chan, P.P., 2016. tRNAscan-SE On-line: integrating search and context for analysis of transfer RNA genes. Nucleic Acids Research 44(W1), W54–W57. 10.1093/nar/gkw413.

Manni, M., Berkeley, M.R., Seppey, M., Simão, F.A., Zdobnov, E.M., 2021. BUSCO Update: Novel and Streamlined Workflows along with Broader and Deeper Phylogenetic Coverage for Scoring of Eukaryotic, Prokaryotic, and Viral Genomes. Molecular Biology and Evolution 38(10), 4647–4654. 10.1093/molbev/msab199.

Mathew, S., Arora, R.D., Prabha, N., Kamble, P., Satpute, S.S., Nagarkar, N.M., 2021. Retroanalytical study of epidemiological factors of rhinosporidiosis. International Archives of Otorhinolaryngology 25, 504–508.

Mendoza, L., Herr, R.A., Arseculeratne, S.N., Ajello, L., 1999. In vitro studies on the mechanisms of endospore release by Rhinosporidium seeberi. Mycopathologia 148(1), 9–15. 10.1023/A:1007108910025.

Mendoza, L., Vilela, R., 2013. Presumptive synchronized nuclear divisions without cytokinesis in the Rhinosporidium seeberi parasitic life cycle. Microbiology 159(Pt_8), 1545–1551. 10.1099/mic.0.068627-0.

Miao, W., Song, L., Ba, S., Zhang, L., Guan, G., Zhang, Z., Ning, K., 2020. Protist 10,000 Genomes Project. Innovation (Camb) 1(3), 100058. 10.1016/j.xinn.2020.100058.

Nawrocki, E.P., Eddy, S.R., 2013. Infernal 1.1: 100-fold faster RNA homology searches. Bioinformatics 29(22), 2933–2935. 10.1093/bioinformatics/btt509.

Olivetta, M., Bhickta, C., Chiaruttini, N., Burns, J., Dudin, O., 2024. A multicellular developmental program in a close animal relative. Nature 635(8038), 382–389. 10.1038/s41586-024-08115-3.

Ontiveros-Palacios, N., Cooke, E., Nawrocki, E.P., Triebel, S., Marz, M., Rivas, E., Griffiths-Jones, S., Petrov, A.I., Bateman, A., Sweeney, B., 2025. Rfam 15: RNA families database in 2025. Nucleic Acids Res 53(D1), D258–d267. 10.1093/nar/gkae1023.

Prabha, N., 2022. Clinical Presentation: Dermatological Spectrum, in: Nagarkar, N.M., Mehta, R. (Eds.), Rhinosporidiosis. Springer Singapore, Singapore, pp. 59–65. 10.1007/978-981-16-8508-8_6.

Prakash, M., Johnny, J.C., 2015. Rhinosporidiosis and the pond. J Pharm Bioallied Sci 7(Suppl 1), S59–62. 10.4103/0975-7406.155804.

Putthia, H., Manjunatha, B.S., Astekar, M., Taufiq, S., 2018. Palatal rhinosporidiosis: an unusual case report and review of the literature. J Korean Assoc Oral Maxillofac Surg 44(6), 293–297. 10.5125/jkaoms.2018.44.6.293.

Rajesh Raju, G., Sandeep, S., 2018. Lacrimal Sac Rhinosporidiosis and Surgical Management by Transnasal Endoscopic Excision: A Case Series. Laryngoscope 128(12), 2693–2696. 10.1002/lary.27322.

Ranganathan, B., Natarajan, K., Nandhan, R., Abdlehamid, A., 2025. Granulomatous disorders of the nose and paranasal sinuses: perspective from low- and middle-income countries. Curr Opin Otolaryngol Head Neck Surg 33(3), 170–175. 10.1097/moo.0000000000001048.

Rice, P., Longden, I., Bleasby, A., 2000. EMBOSS: the European Molecular Biology Open Software Suite. Trends Genet 16(6), 276–277. 10.1016/s0168-9525(00)02024-2.

Saha, S., Mondal, D., Khetawat, D., Roy, A., Chakrabarti, S., Bhattacharya, B., 2002. A molecular approach (multiplex polymerase chain reaction) for diagnosis of rhinosporidiosis. Indian Journal of Otolaryngology and Head and Neck Surgery 54(4), 264–267. 10.1007/BF02993739.

Sarre, L.A., Kim, I.V., Ovchinnikov, V., Olivetta, M., Suga, H., Dudin, O., Sebé-Pedrós, A., de Mendoza, A., 2024. DNA methylation enables recurrent endogenization of giant viruses in an animal relative. Science Advances 10(28), eado6406. doi:10.1126/sciadv.ado6406.

Sasidharan, S.P., James, S., Balan, S., Manakkadan, A., 2025. An optimized protocol for isolating Rhinosporidium seeberi sporangia from rhinosporidiosis tissue and extracting genomic DNA for next-generation sequencing. Molecular Biology Reports 53(1), 117. 10.1007/s11033-025-11280-x.

Shabardina, V., Dharamshi, J.E., Ara, P.S., Antó, M., Bascón, F.J., Suga, H., Marshall, W., Scazzocchio, C., Casacuberta, E., Ruiz-Trillo, I., 2024. Ichthyosporea: a window into the origin of animals. Communications Biology 7(1), 915. 10.1038/s42003-024-06608-5.

Shah, H., Olivetta, M., Bhickta, C., Ronchi, P., Trupinić, M., Tromer, E.C., Tolić, I.M., Schwab, Y., Dudin, O., Dey, G., 2024. Life-cycle-coupled evolution of mitosis in close relatives of animals. Nature 630(8015), 116–122. 10.1038/s41586-024-07430-z.

Suga, H., Chen, Z., de Mendoza, A., Sebé-Pedrós, A., Brown, M.W., Kramer, E., Carr, M., Kerner, P., Vervoort, M., Sánchez-Pons, N., Torruella, G., Derelle, R., Manning, G., Lang, B.F., Russ, C., Haas, B.J., Roger, A.J., Nusbaum, C., Ruiz-Trillo, I., 2013. The Capsaspora genome reveals a complex unicellular prehistory of animals. Nature Communications 4(1), 2325. 10.1038/ncomms3325.

Varghese, L., Kurien, R., Susheel, S., Cherian, L.M., Rebekah, G., Rupa, V., 2021. Rhinosporidiosis—Factors predicting disease recurrence. Mycoses 64(12), 1471–1479. 10.1111/myc.13381.

Vilela, R., Mendoza, L., 2012. The taxonomy and phylogenetics of the human and animal pathogen Rhinosporidium seeberi: a critical review. Rev Iberoam Micol 29(4), 185–199. 10.1016/j.riam.2012.03.012.

Wong, T.K.F., Ly-Trong, N., Ren, H., Demotte, P., Baños, H., Roger, A.J., Susko, E., Bielow, C., De Maio, N., Goldman, N., Hahn, M.W., Dos Reis, M., Vinh, L.S., Huttley, G., Lanfear, R., Minh, B.Q., 2026. IQ-TREE 3: phylogenomic inference software using complex evolutionary models. Mol Biol Evol 43(5). 10.1093/molbev/msag117.

