## Supplementary Figures for "Draft genome assembly of *Rhinosporidium seeberi* provides insights into its genomic landscape and phylogenomic placement"

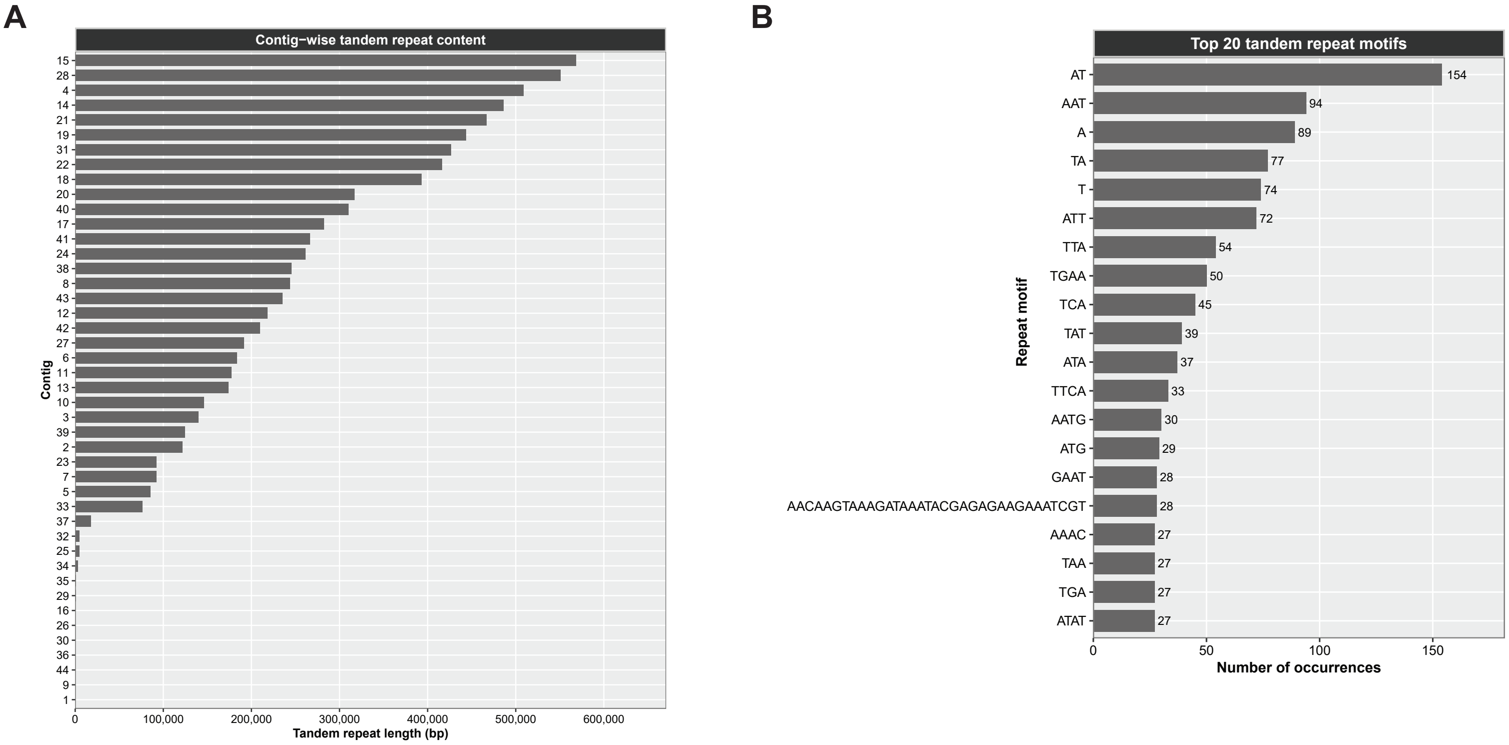



**Fig. S1. Tandem repeat composition and contig-level distribution.** (**A**) Total tandem repeat length per contig, ordered by repeat content. Tandem repeat content was highly uneven across contigs (**B**) The 20 most frequent tandem repeat motifs, ranked by number of occurrences. The AT motif was the most abundant (154 occurrences), followed by AAT (94) and A (89).

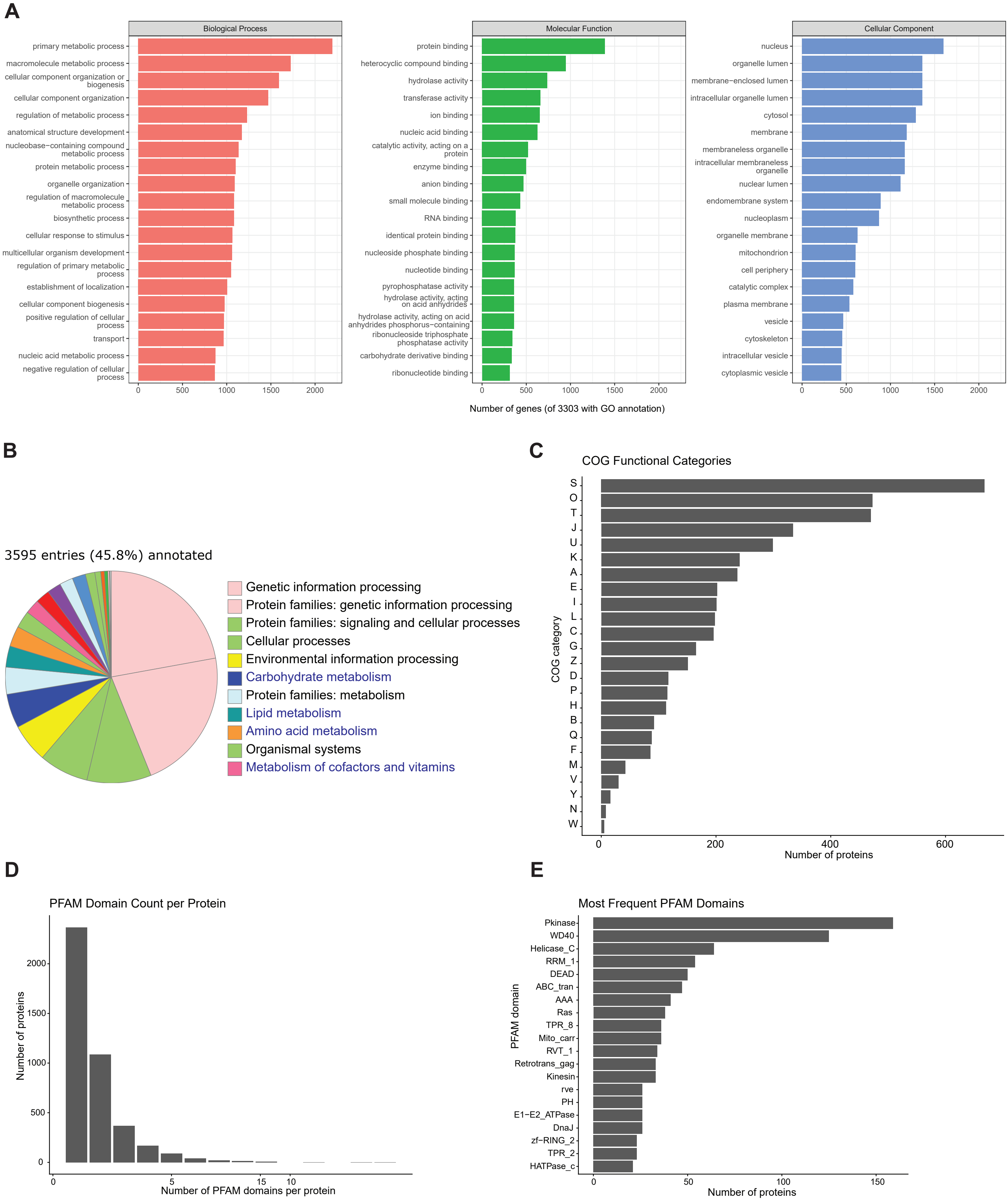

A
Biological Process
primary metabolic process
macromolecule metabolic process
cellular component organization or biogenesis
cellular component organization
regulation of metabolic process
anatomical structure development
nucleobase−containing compound metabolic process
protein metabolic process
organelle organization
regulation of macromolecule metabolic process
biosynthetic process
cellular response to stimulus
multicellular organism development
regulation of primary metabolic process
establishment of localization
cellular component biogenesis
positive regulation of cellular process
transport
nucleic acid metabolic process
negative regulation of cellular process
0 500 1000 1500 2000
Molecular Function
protein binding
heterocyclic compound binding
hydrolase activity
transferase activity
ion binding
nucleic acid binding
catalytic activity, acting on a protein
enzyme binding
anion binding
small molecule binding
RNA binding
identical protein binding
nucleoside phosphate binding
nucleotide binding
pyrophosphatase activity
hydrolase activity, acting on acid anhydrides
hydrolase activity, acting on acid anhydrides phosphorus−containing
ribonucleoside triphosphate phosphatase activity
carbohydrate derivative binding
ribonucleotide binding
0 500 1000 1500 2000
Cellular Component
nucleus
organelle lumen
membrane−enclosed lumen
intracellular organelle lumen
cytosol
membrane
membraneless organelle
intracellular membraneless organelle
nuclear lumen
endomembrane system
nucleoplasm
organelle membrane
mitochondrion
cell periphery
catalytic complex
plasma membrane
vesicle
cytoskeleton
intracellular vesicle
cytoplasmic vesicle
0 500 1000 1500 2000
Number of genes (of 3303 with GO annotation)
B
3595 entries (45.8%) annotated
Genetic information processing
Protein families: genetic information processing
Protein families: signaling and cellular processes
Cellular processes
Environmental information processing
Carbohydrate metabolism
Protein families: metabolism
Lipid metabolism
Amino acid metabolism
Organismal systems
Metabolism of cofactors and vitamins
C
COG Functional Categories
COG category
S
O
T
J
U
K
A
E
I
L
C
G
Z
D
P
H
B
Q
F
M
V
Y
N
W
0 200 400 600
Number of proteins
D
PFAM Domain Count per Protein
Number of proteins
2000
1500
1000
500
0
0 5 15 10
Number of PFAM domains per protein
E
Most Frequent PFAM Domains
PFAM domain
Pkinase
WD40
Helicase_C
RRM_1
DEAD
ABC_tran
AAA
Ras
TPR_8
Mito_carr
RVT_1
Retrotrans_gag
Kinesin
rve
PH
E1−E2_ATPase
DnaJ
zf−RING_2
TPR_2
HATPase_c
0 50 100 150
Number of proteins

**Fig. S2. Functional annotation and domain architecture of the predicted *R. seeberi* proteome.** (**A**) Gene Ontology (GO) classification of the annotated proteins. Bar charts display the top ten enriched terms within the three main categories: Biological Process, Molecular Function, and Cellular Component. The analysis is based on 3,303 genes with assigned GO annotations. (**B**) Pie chart representing the functional classification of the 7,850 predicted proteins using BlastKOALA against the KEGG GENES eukaryote reference database. A total of 3,595 entries (45.8% of the query set) were successfully assigned KEGG Orthology (KO) identifiers across various functional categories. (**C**) Distribution of Clusters of Orthologous Groups (COG) functional categories. The bar chart shows the number of proteins assigned to each standard COG category letter, highlighting the most enriched groups. COG functional categories: S, function unknown; O, posttranslational modification, protein turnover and chaperones; T, signal transduction mechanisms; J, translation, ribosomal structure and biogenesis; U, intracellular trafficking, secretion and vesicular transport; K, transcription; A, RNA processing and modification; E, amino acid transport and metabolism; I, lipid transport and metabolism; L, replication, recombination and repair; C, energy production and conversion; G, carbohydrate transport and metabolism; Z, cytoskeleton; D, cell cycle control, cell division and chromosome partitioning; P, inorganic ion transport and metabolism; H, coenzyme transport and metabolism; B, chromatin structure and dynamics; Q, secondary metabolites biosynthesis, transport and catabolism; F, nucleotide transport and metabolism; M, cell wall/membrane/envelope biogenesis; V, defense mechanisms; Y, nuclear structure; N, cell motility; and W, extracellular structures. (**D**) Histogram showing the distribution of the number of Pfam domains per protein. The majority of the proteome consists of single-domain proteins, with a rapid decline in the frequency of proteins containing multiple domains. (**E**) The most frequent Pfam domains identified across the proteome. The horizontal bar chart displays the top domains (e.g., Pkinase, WD40, Helicase_C) and the corresponding number of proteins containing them.

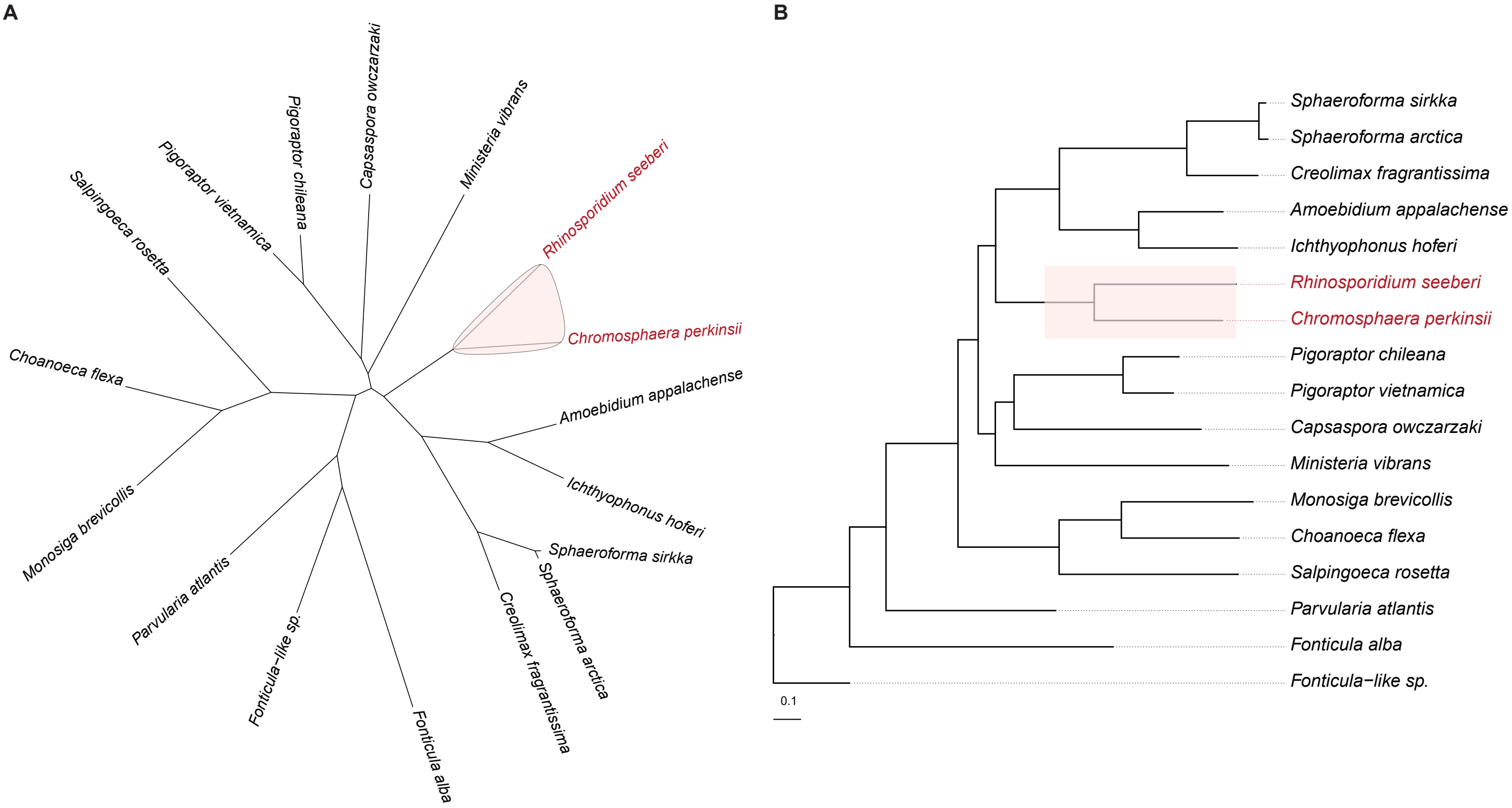



**Fig. S3. OrthoFinder species tree inferred from 559 orthogroups.** (**A**) Unrooted phylogenetic topology generated using the STAG algorithm. (**B**) Rooted phylogenetic tree generated by applying the STRIDE rooting algorithm to the STAG topology. In both the rooted and unrooted topologies, *Rhinosporidium seeberi* (highlighted in red) is resolved as the sister taxon to *Chromosphaera perkinsii* (highlighted in red and shaded pink), indicating that this sister-group relationship is robust and does not depend on root placement. The scale bar in (B) represents 0.1 substitutions per site.
