## Supplementary Methods for "Draft genome assembly of *Rhinosporidium seeberi* provides insights into its genomic landscape and phylogenomic placement"

#### 1. Library Preparation and Sequencing

Library preparation for the short-read sequencing was performed using the QIASeq FX DNA Library Preparation protocol (Cat#180475) by following the manufacturer’s instructions. About 50 ng of Qubit-quantified DNA was enzymatically fragmented, end-repaired and A-tailed in a one-tube reaction using the FX Enzyme Mix provided in the QIASeq FX DNA kit. The end-repaired and adenylated fragments were subjected to adapter ligation, whereby an index-incorporated Illumina adapter was ligated to generate a sequencing library. The library was subjected to 6 cycles of Indexing-PCR (Initial Denaturation at 98˚C for 2 min, cycling (98˚C for 20sec, 60˚C for 30sec, 72˚C for 30sec) and final extension at 72˚C for 1min) to enrich the adapter-tagged fragments. Finally, the amplified library was purified using Cambrian Bioworks CamSelect NGS (#CBWD010) followed by a library quality control check. Illumina-compatible sequencing libraries were quantified by a Qubit fluorometer (Thermo Fisher Scientific, MA, USA), and their fragment size distribution was analysed on an Agilent 4150 TapeStation. Short-read sequencing was performed on the Illumina NovaSeq platform (Illumina, San Diego, CA, USA) using paired-end 150 bp reads (2 × 150 bp)

For long-read nanopore sequencing, the DNA samples were cleaned up using 1X AMPure XP beads (A63880, Beckmann Coulter, USA) to remove any impurities. The cleaned DNA samples were end-repaired using NEBNext® Ultra™ II End Repair/dA-Tailing Module (E7546, New England Biolabs, MA, USA) and cleaned up with 1X AMPure XP beads. Native barcode ligation was performed with Blunt/TA Ligase Master Mix (M0367, New England Biolabs, MA, USA) using barcodes from the SQK-NBD114.96 kit (Oxford Nanopore Technologies, UK). Barcoded samples were cleaned up with 1X AMPure XP beads and quantified using the Qubit™ dsDNA HS assay kit (Q32851, Thermo Fisher Scientific, USA) on a Qubit™ 4 Fluorometer (Q33238, Thermo Fisher Scientific, USA). Barcoded DNA were ligated to sequencing adapters (SQK-NBD114, Oxford Nanopore Technologies, UK) using NEBNext® Quick Ligation Module (E6056, New England Biolabs, MA, USA). The library for nanopore sequencing was quantified using a Qubit 4 Fluorometer and sequenced on a Nanopore PromethION sequencer (PromethION24 and Data Acquisition Unit, Oxford Nanopore Technologies, UK) with a PromethION flow cell (FLO-PRO114M).

#### 2. Adapter trimming of Oxford Nanopore reads

Raw Oxford Nanopore Technologies (ONT) reads in FASTQ format were processed with Porechop v0.2.4 to remove sequencing adapters from the read ends and to split chimeric reads that contained internal adapters (https://github.com/rrwick/Porechop). The raw FASTQ file was supplied as input (-i), the adapter-trimmed reads were written to an output FASTQ file (-o), and the analysis was run with 20 threads (-t 20). The adapter-trimmed reads were used for all downstream long-read analyses.

#### 3. Hybrid genome assembly

The genome was assembled with HASLR-v0.8a1 (Haghshenas et al. 2020), a hybrid assembler. The adapter-trimmed Nanopore reads (-l) were combined with adapter-trimmed, quality-filtered Illumina short reads (-s). The long-read type was set to nanopore (-x nanopore), the estimated genome size was set to 40 Mb (-g 40m), results were written to a designated output folder (-o), and 20 threads were used (-t 20). The final assembly was used for completeness assessment and gene prediction.

#### 4. Assessment of assembly completeness

Genome completeness was assessed with BUSCO (Benchmarking Universal Single-Copy Orthologs) v5.4.7 with eukaryota_odb10 as the lineage dataset (Manni et al. 2021; Huang and Li 2023). The assembly FASTA file was given as input (-i), and the analysis was run in genome mode (-m genome) against the eukaryota_odb10 lineage dataset (-l eukaryota_odb10). Results were stored in a designated output folder (-o). BUSCO classifies the conserved single-copy orthologs it searches for as complete (single-copy or duplicated), fragmented, or missing, and these proportions were used as a measure of assembly completeness.

#### 5. Annotation of repetitive elements

##### 5.1. De novo repeats library construction

A species-specific repeat library was built with RepeatModeler v2.0.9 (Flynn et al. 2020). A database was created from the assembly with BuildDatabase, and RepeatModeler was run with the rmblast v2.17.1+ search engine, 8 threads and random seed 1784717657. Repeat discovery used RepeatScout v1.0.7, RECON v1.10 and RepeatAfterMe v0.0.7, with TRF v4.09 masking tandem repeats during sampling, over three sampling rounds. Consensus sequences were classified with RepeatClassifier v2.0.9 against Dfam 4.0 (released 22 May 2026; 18,011 repeat proteins and 30,659 consensus sequences).

##### 5.2. Interspersed repeat annotation

The assembly was masked with RepeatMasker v4.2.4 using the NCBI RMBlast v2.17.1+ search engine and the classified RepeatModeler library (consensi.fa.classified) supplied as a custom library. Although FamDB Dfam 4.0 was installed, no Dfam or RepBase reference families were included in the search, so the annotation reflects the *de novo* library alone. The assembly was processed in batches, with simple repeats and low-complexity regions identified in the same run and excluded from the interspersed repeat totals. Overlapping alignments were resolved with RepeatMasker’s ProcessRepeats module. The repeat counts, lengths and genome percentages were taken from the resulting summary table.

##### 5.3. Tandem repeat detection

Tandem repeats were identified with Tandem Repeats Finder v4.10.0-rc.2 (Benson 1999) with the parameters match = 2, mismatch = 3, indel = 3, match probability = 80, indel probability = 10, minimum alignment score = 50 and maximum period = 2000 (-d -h), applied to all sequences. Raw predictions were converted to BED format. Overlapping or book-ended predictions were merged into non-redundant regions with bedtools sort and bedtools merge [2.31.1] (Quinlan and Hall 2010) using default settings (no distance threshold, regardless of motif). Genome occupancy was calculated as the total length of merged regions divided by the assembly length. Raw predictions were also exported to GFF3 and tab-delimited tables with custom awk scripts. Locus counts, repeat lengths and motif periods were summarised from the raw predictions with a custom Python script.

#### 6. Prediction of protein-coding genes

Protein-coding genes were predicted with BRAKER v3.0.8, which integrates GeneMark and AUGUSTUS and merges their predictions with TSEBRA (Transcript Selector for BRAKER) (Gabriel et al. 2024). Protein homology was used as extrinsic evidence. The reference protein set from *Sphaeroforma arctica* JP610 (Sphaeroforma_arctica_JP610_protein.fasta) was supplied with --prot_seq, and ProtHint used it to generate the protein hints (intron and splice-site evidence) that guide training and gene prediction. The assembly (asm.final.fa) was provided with --genome, and the trained AUGUSTUS parameter set was assigned the species name Rhinosporidium (--species=Rhinosporidium). Predictions were written in GFF3 format (--gff3), and up to 30 threads were allowed (--threads=30). The locations of the required dependencies were specified with the following options: (--AUGUSTUS_CONFIG_PATH and --AUGUSTUS_SCRIPTS_PATH for the AUGUSTUS configuration and scripts folders, --CDBTOOLS_PATH for cdbfasta, --DIAMOND_PATH for DIAMOND, --BLAST_PATH for NCBI BLAST, --GENEMARK_PATH for GeneMark, --SAMTOOLS_PATH for SAMtools, --PYTHON3_PATH for Python 3, --BAMTOOLS_PATH for BamTools, --PROTHINT_PATH for ProtHint, and --TSEBRA_PATH for TSEBRA.)

#### 7. Functional annotation of predicted proteins

The predicted protein sequences of *Rhinosporidium seeberi* were annotated using eggNOG-mapper v2.1.12 against the eggNOG 5.0.2 database. The predicted protein sequences in FASTA format were uploaded to the eggNOG-mapper web server. The data type was set to protein FASTA, and the search was run against the eggNOG 5 database. eggNOG-mapper assigns orthologous groups and transfers functional annotations from the best-matching orthologs, including COG functional categories, Gene Ontology (GO) terms, KEGG pathways and orthologs, and preferred gene names.

Protein sequences were searched using DIAMOND, with the analysis performed in protein mode. DIAMOND searches were conducted using an E-value threshold of $1 \times 10^{-3}$, a minimum bit score of 60, a minimum sequence identity of 40%, and minimum query and subject coverage thresholds of 20%. DIAMOND warnings related to sequence content were ignored during the search. Seed orthologs were identified using an automatically determined taxonomic scope (auto), and all target orthologs were considered for functional annotation transfer. Gene Ontology (GO) annotations were restricted to non-electronic evidence. Pfam domain realignment was not performed. The eggNOG-mapper annotations were used for downstream functional characterisation of the predicted *R. seeberi* proteome, including identification of orthologous groups, functional descriptions, Gene Ontology terms, enzyme annotations, and KEGG-related functional assignments. The resulting annotation and ortholog files were retained for subsequent functional and metabolic analyses.

Protein domain architecture analysis was performed using the Pfam domain assignments extracted from the PFAMs field of the eggNOG-mapper annotation file. Domain abundance was calculated as the number of proteins containing each domain, with percentages calculated relative to the Pfam-annotated proteins. Protein-level domain architectures were characterised by the number and combinations of domains assigned to each protein, and recurrent architectures were identified by their frequency across the predicted proteome.

For proteins containing two or more distinct Pfam domains, all unique, unordered domain pairs were enumerated, and their co-occurrence was counted across proteins. For each domain pair A–B, we recorded the number of proteins containing both domains ($n_{AB}$), the number containing each domain individually ($n_A$ and $n_B$), and the number containing at least one of the two domains ($n_A + n_B - n_{AB}$). Pairwise co-occurrence was summarised using the Jaccard index, calculated as $n_{AB} / (n_A + n_B - n_{AB})$, and the percentage of Pfam-annotated proteins containing both domains, calculated as $n_{AB} / 4,169 \times 100$. Domain pairs were ranked first by shared protein count ($n_{AB}$) and then by Jaccard index. This analysis was descriptive, and no statistical hypothesis testing, enrichment analysis or multiple-testing correction was performed. Therefore, domain co-occurrence was not interpreted as evidence of statistical association.

#### 8. Non-coding RNA annotation

The *R. seeberi* assembly was annotated for non-coding RNAs with Infernal v1.1.5 (Nawrocki and Eddy 2013) and Rfam release 15.1 (Ontiveros-Palacios et al. 2025), and separately for tRNAs with tRNAscan-SE v2.0.13 (Lowe and Chan 2016; Chan et al. 2021). For the Rfam search, the covariance-model library and clan file were downloaded from the EBI FTP site (https://ftp.ebi.ac.uk/pub/databases/Rfam/CURRENT/), and the library was indexed with cmpress. The search space (-Z) was set to twice the genome length in Mb to account for both strands. cmscan was run with each family’s gathering threshold (--cut_ga), Rfam-level heuristic filters (--rfam), full covariance-model scoring for all models (--nohmmonly), the clan file (--clanin) and tabular output format 2 (--fmt 2), using 16 threads.

Overlaps were resolved with a custom script. Hits were grouped by sequence and ranked by bit score, and each was kept unless it overlapped by at least 1 nt, on either strand, a kept hit from the same clan; families outside any clan were compared only with themselves. Remaining overlaps between unclanned families were collapsed manually to the higher-scoring hit. Each family was assigned a GFF3 feature class (rRNA, tRNA, snRNA, snoRNA, ribozyme, cis-regulatory element, or generic ncRNA) by ordered keyword matching on the type field of the Rfam family table, and hits were exported as GFF3 and a per-family summary.

tRNAs were predicted with tRNAscan-SE in eukaryotic mode (-E) (covariance models: TRNAinf-euk, TRNAinf-euk-SeC) with isotype-specific rescanning (-s). The first pass used Infernal cmsearch with the eukaryotic tRNA and selenocysteine models at a score cutoff of 10. Candidates were then re-scored against both models, checked for truncation, and assigned an isotype and anticodon with the isotype-specific model set, with introns and pseudogenes flagged. The two annotations were integrated by excluding Rfam hits classified as tRNA-like from the combined annotation, so that tRNAscan-SE genes represent all tRNAs. The same-strand overlaps of at least 1 bp between the two sets were tabulated for review. Since tRNAscan-SE provides isotype, anticodon, intron and pseudogene information, its genes replaced the Rfam tRNA features.

#### 9. Metabolic pathway reconstruction and annotation

For metabolic reconstruction, we extracted KEGG Orthology (KO) identifiers assigned to the predicted proteins from the eggNOG-mapper annotation output. Where multiple KO identifiers were assigned to a protein, the individual identifiers were separated, and the ko: prefix was removed. Duplicate KO identifiers were removed to generate a non-redundant KEGG KO list. A protein-to-KO mapping was retained to associate each KEGG functional assignment with its corresponding predicted *R. seeberi* protein. Enzyme Commission (EC) numbers were independently extracted from the annotation results to provide complementary information on predicted enzymatic functions.

The complete non-redundant set of KEGG KO identifiers was used for metabolic pathway reconstruction using the KEGG Mapper Reconstruction tool (https://www.kegg.jp/kegg/mapper/reconstruct.html) (Accessed on 12.10.2026). The KO identifiers were mapped onto KEGG pathway maps to identify metabolic pathways represented in the predicted *R. seeberi* proteome.

Pathway representation was evaluated by examining the constituent KO assignments within each KEGG pathway rather than relying on the presence or absence of individual marker enzymes alone. KEGG functional modules were additionally examined where applicable to assess the representation of functionally related groups of reactions. Pathways containing all or most of their expected constituent functions were considered complete or near complete, whereas pathways for which only a subset of constituent KO assignments was detected were considered partially represented. The resulting KEGG pathway and module assignments were compiled to characterise the predicted metabolic potential of *R. seeberi*.

#### 10. Comparative genomics analysis

##### 10.1. Taxon sampling for comparative genomics analysis

Taxa were selected from the NCBI Taxonomy database accessed on 13.08.2026, based on genome availability (https://www.ncbi.nlm.nih.gov/datasets/taxonomy/). The ingroup was the class Ichthyosporea, represented by *Sphaeroforma arctica*, *Sphaeroforma Sirkka*, *Creolimax fragrantissima*, *Amoebidium appalachense*, *Ichthyophonus hoferi,* *Abeoforma whisleri*, *Chromosphaera perkinsii¸* *Abeoforma whisleri*, *Pirum gemmata*. The outgroup consisted of the two closest lineages: Choanoflagellata (*Monosiga brevicollis,* *Salpingoeca* rosetta, *Choanoeca flexa*), Filasterea (*Capsaspora owczarzaki*, *Ministeria vibrans*, *Pigoraptor chileana*, *Pigoraptor vietnamica*) and Rotosphaerida (*Fonticula alba*, *Parvularia atlantis,* *Fonticula-like sp.*).

Genome assembly records for each Taxonomy ID were retrieved from the NCBI Datasets REST API (v2) using a Python script. For each assembly, we recorded the accession, assembly level, release date, and number of scaffolds. Taxa without assemblies were recorded as such. GenBank (GCA) and RefSeq (GCF) records of the same assembly were treated as one genome, and the RefSeq record was kept when available. For species with several assemblies, one was chosen by assembly level (complete genome > chromosome > scaffold > contig), then fewest scaffolds, then most recent release date. Selections were checked manually so that each taxon was represented by one assembly.

Genome assembly completeness was assessed for these datasets using Benchmarking Universal Single-Copy Orthologs (BUSCO) analysis (version 6.1.0) against the eukaryota_odb12 lineage dataset, comprising 129 BUSCO groups. MetaEuk was used as the gene prediction tool. Complete BUSCOs comprise single-copy (S) and duplicated (D) orthologs, whereas fragmented (F) and missing (M) BUSCOs represent partially recovered and undetected orthologs, respectively. Percentages are calculated relative to the total number of BUSCO groups in the lineage dataset.

##### 10.2. BRAKER3 gene prediction and Proteome annotation

Gene prediction for the downloaded genome dataset was performed using BRAKER3 with the genome assembly as input. BRAKER was run in self-training mode (--esmode) for five training rounds, with GFF3 output enabled. AUGUSTUS was used for ab initio gene prediction, with an existing species-specific parameter set and the --useexisting option in the Galaxy environment (The Galaxy 2026). Alternative transcripts supported by evidence were retained (--alternatives-from-evidence=true). The analysis was performed using two computational threads (or the number of threads allocated by the Galaxy environment).

The genome assemblies of *Abeoforma whisleri* and *Pirum gemmata* exhibited substantial fragmentation, comprising 71,510 and 76,845 contigs, respectively, with neither assembly containing contigs ≥50 kb. Only 188 and 53 contigs, respectively, were ≥10 kb, and BUSCO analysis revealed very low completeness (1.6% and 4.7%, respectively). Due to these factors, annotation of protein-coding genes using BRAKER3 failed. Therefore, both species were excluded from downstream phylogenomic analyses.

Coding DNA sequences (CDS) and their corresponding protein sequences were extracted from the genome assemblies using gffread. The corrected GFF3 annotation files and corresponding genomic FASTA sequences were used as inputs to retrieve CDS sequences and translate them into amino acid sequences. The resulting protein FASTA files were subsequently used for orthology inference and comparative phylogenomic analyses.

Proteomes were checked with custom Bash/awk and Python scripts for protein counts, length distributions, duplicate identifiers and sequences, stop symbols, non-standard characters, and isoforms. Every gene had a .t1 transcript, so one protein per gene was kept by retaining .t1 and excluding alternative isoforms. Terminal stop symbols (*) were removed. Short proteins and duplicate sequences were retained. Non-amino-acid “.” characters within sequences were converted to X, leaving FASTA headers unchanged. A final check confirmed 17 proteomes with no duplicate identifiers, empty sequences, stop symbols, or characters other than the 20 standard amino acids and X.

#### 10.3. Orthogroup inference and species tree reconstruction

Orthogroups were inferred with OrthoFinder v3.1.5 (Emms and Kelly 2015, 2019) from the 17 final proteomes (206,548 proteins). Sequence similarity searches were performed with DIAMOND v2.2.5 (Buchfink et al. 2015) using the BLOSUM62 scoring matrix (gap open penalty 11, gap extend penalty 1). Orthogroups were clustered with the Markov Cluster Algorithm (MCL) v22.282 (Van Dongen 2008) at the default inflation parameter of 1.2. Multiple sequence alignments were generated with FAMSA v2.4.1 (Deorowicz et al. 2016), and gene trees were inferred with FastTree v2.2.0 (Price et al. 2010). We inferred the species tree using the Species Tree Inference from All Genes (STAG) method and rooted it using Species Tree Root Inference from Duplication Events (STRIDE), as implemented in OrthoFinder. All other parameters were set to their defaults, and the analysis was run with 6 threads.

#### 10.4. Phylogenomic analysis using strict single-copy orthologues

To independently evaluate the robustness of the inferred species relationships, a concatenation-based maximum-likelihood phylogenomic analysis was performed using strict single-copy orthogroups identified by OrthoFinder v3.1.5 (Emms and Kelly 2015, 2019). A total of 118 strict single-copy orthogroups, each containing one representative protein sequence from each of the 17 sampled taxa, were selected. The corresponding protein sequences were aligned independently using MAFFT v7.526 with automatic algorithm selection (--auto) (Katoh and Standley 2013). All 118 alignments were checked to confirm the presence of all 17 taxa and consistency of aligned sequence lengths. No additional alignment trimming was performed.

The individual alignments were concatenated in orthogroup order to generate a protein supermatrix comprising 155,538 amino-acid positions. Gene identifiers were mapped to their corresponding taxa using the OrthoFinder Orthogroups.tsv file, and sequence membership was checked to ensure that each orthogroup contributed exactly one sequence per taxon. The 118 orthogroup alignments were initially retained as separate partitions for phylogenetic inference. Maximum-likelihood phylogenetic inference was performed using IQ-TREE v3.1.3 (Wong et al. 2026). Model selection and partition merging were conducted using ModelFinder (MFP+MERGE) (Kalyaanamoorthy et al. 2017), which reduced the initial 118 orthogroup partitions to 16 merged partitions. Branch support was evaluated using 1,000 ultrafast bootstrap replicates (Hoang et al. 2018) and 1,000 Shimodaira–Hasegawa approximate likelihood-ratio test (SH-aLRT) replicates (Guindon et al. 2010). The resulting phylogeny was compared with the OrthoFinder species tree inferred from 559 orthogroups to assess the robustness of the inferred relationships.

### References


Benson G (1999) Tandem repeats finder: a program to analyze DNA sequences. Nucleic Acids Research 27 (2):573-580. doi:10.1093/nar/27.2.573

Buchfink B, Xie C, Huson DH (2015) Fast and sensitive protein alignment using DIAMOND. Nat Methods 12 (1):59-60. doi:10.1038/nmeth.3176

Chan Patricia P, Lin Brian Y, Mak Allysia J, Lowe Todd M (2021) tRNAscan-SE 2.0: improved detection and functional classification of transfer RNA genes. Nucleic Acids Research 49 (16):9077-9096. doi:10.1093/nar/gkab688

Deorowicz S, Debudaj-Grabysz A, Gudyś A (2016) FAMSA: Fast and accurate multiple sequence alignment of huge protein families. Sci Rep 6:33964. doi:10.1038/srep33964

Emms DM, Kelly S (2015) OrthoFinder: solving fundamental biases in whole genome comparisons dramatically improves orthogroup inference accuracy. Genome Biology 16 (1):157. doi:10.1186/s13059-015-0721-2

Emms DM, Kelly S (2019) OrthoFinder: phylogenetic orthology inference for comparative genomics. Genome Biology 20 (1):238. doi:10.1186/s13059-019-1832-y

Flynn JM, Hubley R, Goubert C, Rosen J, Clark AG, Feschotte C, Smit AF (2020) RepeatModeler2 for automated genomic discovery of transposable element families. Proc Natl Acad Sci U S A 117 (17):9451-9457. doi:10.1073/pnas.1921046117

Gabriel L, Brůna T, Hoff KJ, Ebel M, Lomsadze A, Borodovsky M, Stanke M (2024) BRAKER3: Fully automated genome annotation using RNA-seq and protein evidence with GeneMark-ETP, AUGUSTUS and TSEBRA. bioRxiv. doi:10.1101/2023.06.10.544449

Guindon S, Dufayard J-F, Lefort V, Anisimova M, Hordijk W, Gascuel O (2010) New Algorithms and Methods to Estimate Maximum-Likelihood Phylogenies: Assessing the Performance of PhyML 3.0. Systematic Biology 59 (3):307-321. doi:10.1093/sysbio/syq010

Haghshenas E, Asghari H, Stoye J, Chauve C, Hach F (2020) HASLR: Fast Hybrid Assembly of Long Reads. iScience 23 (8). doi:10.1016/j.isci.2020.101389

Hoang DT, Chernomor O, von Haeseler A, Minh BQ, Vinh LS (2018) UFBoot2: Improving the Ultrafast Bootstrap Approximation. Mol Biol Evol 35 (2):518-522. doi:10.1093/molbev/msx281

Huang N, Li H (2023) compleasm: a faster and more accurate reimplementation of BUSCO. Bioinformatics 39 (10):btad595. doi:10.1093/bioinformatics/btad595

Kalyaanamoorthy S, Minh BQ, Wong TKF, von Haeseler A, Jermiin LS (2017) ModelFinder: fast model selection for accurate phylogenetic estimates. Nature Methods 14 (6):587-589. doi:10.1038/nmeth.4285

Katoh K, Standley DM (2013) MAFFT multiple sequence alignment software version 7: improvements in performance and usability. Mol Biol Evol 30 (4):772-780. doi:10.1093/molbev/mst010

Lowe TM, Chan PP (2016) tRNAscan-SE On-line: integrating search and context for analysis of transfer RNA genes. Nucleic Acids Research 44 (W1):W54-W57. doi:10.1093/nar/gkw413

Manni M, Berkeley MR, Seppey M, Simão FA, Zdobnov EM (2021) BUSCO Update: Novel and Streamlined Workflows along with Broader and Deeper Phylogenetic Coverage for Scoring of Eukaryotic, Prokaryotic, and Viral Genomes. Molecular Biology and Evolution 38 (10):4647-4654. doi:10.1093/molbev/msab199

Nawrocki EP, Eddy SR (2013) Infernal 1.1: 100-fold faster RNA homology searches. Bioinformatics 29 (22):2933-2935. doi:10.1093/bioinformatics/btt509

Ontiveros-Palacios N, Cooke E, Nawrocki EP, Triebel S, Marz M, Rivas E, Griffiths-Jones S, Petrov AI, Bateman A, Sweeney B (2025) Rfam 15: RNA families database in 2025. Nucleic Acids Res 53 (D1):D258-d267. doi:10.1093/nar/gkae1023

Price MN, Dehal PS, Arkin AP (2010) FastTree 2--approximately maximum-likelihood trees for large alignments. PLoS One 5 (3):e9490. doi:10.1371/journal.pone.0009490

Quinlan AR, Hall IM (2010) BEDTools: a flexible suite of utilities for comparing genomic features. Bioinformatics 26 (6):841-842. doi:10.1093/bioinformatics/btq033

The Galaxy C (2026) Galaxy for accessible, reproducible, and collaborative data analyses: 2026 update. Nucleic Acids Research 54 (W1):W105-W116. doi:10.1093/nar/gkag469

Van Dongen S (2008) Graph Clustering Via a Discrete Uncoupling Process. SIAM Journal on Matrix Analysis and Applications 30 (1):121-141. doi:10.1137/040608635

Wong TKF, Ly-Trong N, Ren H, Demotte P, Baños H, Roger AJ, Susko E, Bielow C, De Maio N, Goldman N, Hahn MW, Dos Reis M, Vinh LS, Huttley G, Lanfear R, Minh BQ (2026) IQ-TREE 3: phylogenomic inference software using complex evolutionary models. Mol Biol Evol 43 (5). doi:10.1093/molbev/msag117
